# High-Throughput Profiling Approach of Adaptive and Innate Immunity Cross-Talk Reveals Enhancers of Monocyte Priming

**DOI:** 10.64898/2026.11.30.770140

**Authors:** Magdalena Shumanska, Josephine Blersch, Marc Sylvester, Birgit Friedrichs, Dominik Stappert, Philip Denner

## Abstract

Adaptive and innate immune cell communication is essential for systemic homeostasis and regulation of inflammation. Activated T-cell-secreted cytokines, for instance, have a clear effect on circulating monocytes. Nevertheless, how spatiotemporal dynamics of T-cells shape monocyte function and differentiation still remains poorly understood. In this study, we describe and validate a novel automated high-throughput assay which allows a donor-matched evaluation of T-cell-secreted proteins on monocyte priming and inflammasome activation. By combining single-cell high content imaging and cytokine quantification, we identified soluble CD44 as a key player in monocyte priming, alongside cytokines such as IFNγ and IL-21. Furthermore, we recognized the role of the JAK/STAT signaling pathway in these processes. This assay can be used for profiling patient-specific immune responses, identifying biomarkers of early-stage inflammatory disease, and drug and compound screening through matching T-cell activation responses with monocyte function and inflammasome activation.

**One Sentence Summary:** An automated, donor-matched high-throughput assay integrates single-cell imaging and cytokine profiling to uncover how T cell-secreted proteins drive monocyte priming, enabling personalized immune profiling.

## INTRODUCTION

Orchestrated communication between innate and adaptive immunity drives the body’s primary defense against pathogens and disease. At the center of this cellular and molecular cross-talk is the synergistic interaction of T-cells and myeloid cells. T-cells actively and dynamically affect surrounding monocytes by direct cell-cell interaction (T-cell-monocyte complex formation) and by indirect cytokine and chemokine regulation (*1*, *2*). Both types of interaction are complex in nature, but essential for precise regulation of the inflammatory landscape. Using different techniques, the presence of T-cell-monocyte complexes has been described in the context of chronic inflammation, infection, cancer, and autoimmune disorders (*3*, *4*). More importantly, effects of certain T-cell-secreted cytokines on circulating monocytes, as well as tissue-resident macrophages, dendritic cells and microglia, have been clearly defined to date. For instance, peripheral activated T-cells are known to infiltrate the brain (*5–7*), subsequently triggering a pro-inflammatory cascade. Driven largely by varying levels of cytokines such as interferon gamma (IFNγ) and tumor necrosis factor-alpha (TNFα) (*8*), among others, this process promotes monocyte migration and differentiation into distinct dendritic cell subtypes (*9*, *10*). IFNγ, primarily secreted by activated CD8+ cells and Th1 cells, has been shown to strongly influence blood-brain-barrier dysfunction and progression of neurodegeneration (*11–14*) by driving subset-dependent inflammatory changes in monocytes (*15*). Moreover, IFNγ stimulation of microglia induces moderate proliferation and activation, contributing to cognitive impairment (*16*). TNFα, secreted by many T-cell subtypes, amplifies pro-inflammatory cascades and promotes monocyte polarization to M1 macrophages. At homeostatic levels, TNFα is highly beneficial for immune cell survival and activity, whereas at pathological levels, it can promote autoimmunity and neurodegeneration (*17–22*). In the context of rheumatoid arthritis for instance, dysregulated IFNγ and TNFα production is known to influence monocyte polarization, reactive oxygen species production, and even apoptosis (*23*). Contributing to the complexity of T-cell-monocyte milieus are anti-inflammatory mediators such as interleukin 10 and 4 (*24*, *25*), cytolytic molecules (granzymes), protein-enriched exosomes, and soluble receptors – all of which can have various effector functions in monocyte regulation (*26*).

Despite the vast scientific evidence on single cytokine signaling and modulation, the combinatorial and spatiotemporal dynamics of T-cell-secreted molecules, and their effects on monocytes in both physiological and diseased states, are not fully understood. Peripheral blood mononuclear cell (PBMC)-based assays have become a gold standard for generating disease-specific signatures and cytokine/chemokine assessments due to their vast availability and low cost (*27*). However, PBMC datasets are challenging for interpretation given that cytokine environments arise from contributions of and consumptions by a mixed pool of cells at once. This cellular complexity introduces significant experimental confounding factors, as these cell populations engage in non-specific activation, consume essential survival factors, or secrete independent baseline cytokines, making it difficult to attribute downstream effects to a specific pathway (*28–32*). Furthermore, many published PBMC-based assay protocols require prolonged PBMC culture (ranging from 12 hours to 7 days post-thawing) (*33*, *34*), making the study of T-cell-monocyte interactions difficult. On one hand monocytes are highly sensitive and either begin to differentiate shortly after start of culture or they become apoptotic, and on the other hand T-cells require at least 72 hours to reach their full activation potential and to secrete high concentrations of most effector molecules (*35–37*).

Here, we describe a high-throughput, multiparametric, primary human immune cell-based assay that allows accurate investigation of cross-talk and kinetics between adaptive and innate immune cells. The assay evaluates the effect of T-cell-secreted proteins on monocyte function and inflammasome activation in a controlled manner. We take advantage of culturing primary human T-cells and generating cytokine-rich culture supernatants which are utilized throughout short-term culture of primary human monocytes isolated from a matching donor. Combining high content imaging and cytokine quantification readouts, we identify key T-cell-secreted proteins which enhance lipopolysaccharide (LPS)-mediated Toll-like receptor (TLR) activation of monocytes (referred to as *monocyte priming*), as well as subsequent TNFα and IL1β expression and release (referred to as *monocyte activation*). While TNFα is synthesized as a membrane-bound precursor and rapidly cleaved for direct extracellular secretion, IL1β requires a two-step activation process through caspase-1 and gasdermin D (*38*, *39*). Both of these distinct release processes are successfully captured in our assay. Finally, by interfering with the JAK/STAT signaling cascade, we provide mechanistic clues into how upstream cytokine networks can exacerbate subsequent inflammation. Ultimately, our streamlined assay provides a powerful translational platform for uncovering novel therapeutic targets and disease-specific signatures through matching T-cell activation responses and kinetics with monocyte priming and activation patterns.

## RESULTS

### Miniaturization of T-cell activation allows for pathway modulation screening and evaluation of donor variability

Evaluating T-cell activation *in vitro* presents significant technical complexities. To successfully activate a T-cell, a convergence of at least two signals is required: T-cell receptor activation via CD3, followed by a co-stimulation signal through CD28. In addition, T-cell activation patterns and proliferation fully depend on the kinetics of cytokine secretion (third activation signal) (*40*). Therefore, capturing a complete T-cell response requires multiparametric tracking in dynamic time frames.

To establish a high-throughput T-cell activation assay, we initially isolated naive pan-T-cells from anonymized healthy human donors, seeded them in a 384-well plate format, and activated them with anti-CD3/CD28 antibody solution (**Figure 1**; full assay scheme shown in Figure 1A). T-cell viability was preserved 72 hrs after activation (> 90%, Figure 1B) and the cell purity after isolation, assessed by cell surface expression of CD3, remained consistently high (> 90%, Figure 1C) without major donor-to-donor variation. Furthermore, secretion of key effector T-cell cytokines such as IL-2 (Figure 1D), TNFα (Figure 1E) and IFNγ (Figure 1F) was elevated 72 hours after activation compared to naive T-cells, with expected biological donor-to-donor heterogeneity (assay technical quality control metrics are given in Table S1).

**Fig. 1.**
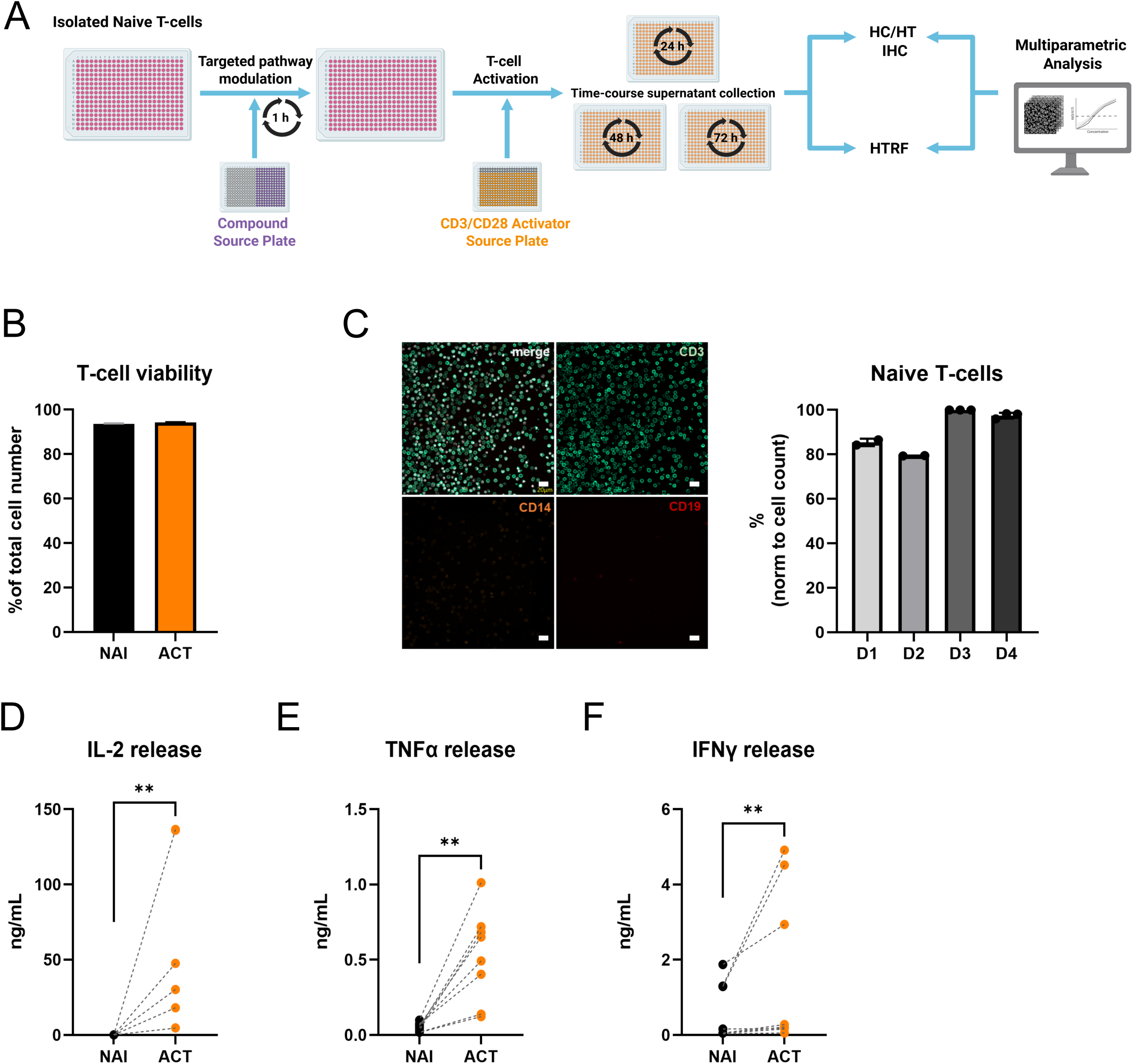
Establishment of a high-throughput T-cell activation assay. **(A)** Schematic representation of T-cell activation assay design starting from cell seeding in a 384-well format, targeted pathway modulation with compounds (1 hr) and T-cell activation with an anti-CD3/CD28 antibody solution (total of 72 hrs). At timepoints of 24-, 48- and 72-hrs, T-cell supernatants are collected in separate 384-well plates for cytokine quantifications. Final assay readouts include high content immunofluorescence and cytokine release quantification, followed by multiparametric analysis. Scheme created with BioRender.com. (**B)** Preserved T-cell viability (> 90%) after 72 hrs of activation. Data are given as mean ± SEM of % of live cells from 3 individual donors. Cell counts determined by automated image analysis based on Hoechst33342 signals (average of 16 imaged fields per well) **(C)** Immunofluorescence images of one representative T-cell donor/sample. Scale bar = 20 µm. Quantification of marker expression in 4 individual donors (D1-D4; T-cell marker CD3) showed an average T-cell purity of 90% after negative isolation. Data are given as mean ± SD of % of T-cells. Upon 72 hrs of activation, T-cells upregulate secretion of multiple key cytokines, including: **(D)** IL-2, **(E)** TNFα and **(F)** IFNγ. Each point in graphs D-F represents one donor. Statistical evaluation was done using Wilcoxon matched-pairs signed rank test. Significance (*p*) values are marked with ** for *p* ≤ 0.01 and ns for not significant. NAI=Naive (black); ACT=Activated (72 hrs; orange).

After confirming effective T-cell activation, we proceeded by designing the miniaturized assay to capture the dynamics of the activation process by establishing automated supernatant sampling windows as 24-, 48- and 72-hours post-T-cell activation and performing a multi-kinetic analysis, including immunofluorescent high content imaging at assay end-point. By integrating targeted pathway modulation prior to the T-cell activation step, we successfully created a robust platform capable of characterizing T-cell activation and screening immunomodulatory compounds (Figure 1A) on multiple donors simultaneously.

### High-throughput *ex vivo* monocyte assay mimics classical toll-like receptor inflammasome responses and can be used to evaluate various stimuli effects

The establishment of a robust high-throughput T-cell activation assay served as a foundational framework for characterizing T-cell responses and bridging those to monocyte function. Before looking into effects of T-cells on monocyte function, we required a similar automated high-throughput setup for characterizing the two-stage process of monocyte priming and activation. To that end, we isolated naive monocytes from anonymized healthy human donors and seeded them in a 384-well plate format. Adapting from a previously-validated, *ex vivo* PBMC-based assay by Blersch et al. (*41*), we performed automated monocyte priming and activation steps (**Figure 2A**) using LPS and LPS+ATP, respectively. At assay endpoint, monocyte supernatants were collected and cytokine release was quantified, while fixed monocytes were analyzed by single-cell high content imaging. In this manner, monocytes from several donors can easily be screened per 384-well plate, and effects of different molecules, drugs and formulations on monocyte priming and/or activation (Figure 2A, magenta stars) can be assessed.

**Fig. 2.**
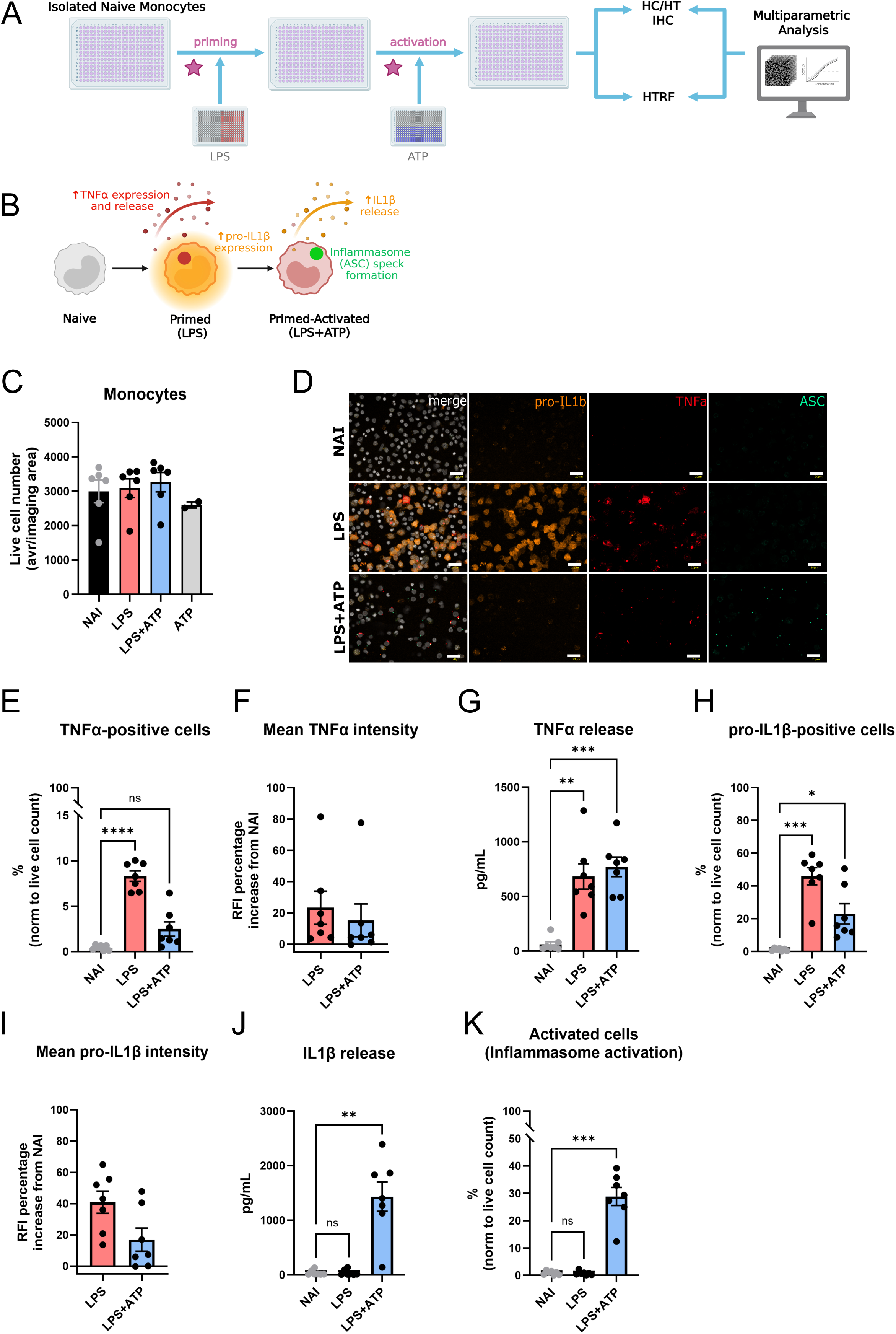
***Ex vivo* monocyte priming and activation assay using isolated human monocytes recapitulates classical *in vivo* TLR-inflammasome responses. Schematic representations of:** (A) monocyte assay design starting from cell seeding in a 384-well format, LPS-priming (1.5 hrs), and ATP-activation (30 min), and (B) events occurring after monocyte priming (increase of both pro-IL1β and TNFα protein expression, as well as increased release of TNFα cytokine) and activation (formation of inflammasome specks, visualized by ASC staining, and an increased release of IL1β cytokine). Assay readouts include high content single-cell immunofluorescence and cytokine release quantification, followed by multiparametric analyses. Compound effects on cell priming and/or activation can be investigated at the respective steps marked with a star. Schemes created with BioRender.com. (C) Average counts of viable monocytes quantified per imaging area in a 384-well plate (16 imaged fields in total) based on Hoechst33342 signals. Priming and activation stimuli did not affect monocyte viability. (D) Immunofluorescence images (naive (top), LPS-primed (middle) and LPS+ATP-activated (bottom) monocytes) of one representative donor. Markers include pro-IL1β (orange), TNFα (red), ASC (green dots) and Hoechst33342 (white nuclei). Scale bar = 20 µm. (E) LPS-priming increased the percentage of TNFα-positive monocytes, as well as overall TNFα protein expression on the cell surface, evident by an increase in mean TNFα intensity (F) compared to naive monocytes. (G) High release of TNFα cytokine was detected upon both monocyte priming and activation. (H-I) A significantly higher percentage of monocytes expressing pro-IL1β quantified upon LPS-priming. This percentage decreased after ATP-activation, where a high release of IL1β cytokine was detected – (J). (K) Quantification of inflammasome ASC-speck formation showed a high increase in primed and activated monocytes. Each point in the graphs represents one donor. Data show 8 individual runs. Statistical evaluation was done using Welch multiple comparisons ANOVA with Dunnett T3 correction. Significance (*p*) values are marked with * for *p* ≤ 0.05, ** for *p* ≤ 0.01, *** for *p* ≤ 0.001, **** for *p* < 0.0001, and ns for not significant. NAI=Naive; LPS=Lipopolysaccharide (Primed monocytes); LPS+ATP=Lipopolysaccharide + Adenosine Triphosphate (Primed and activated monocytes).

During the priming phase, monocytes recognize a primary stimulus (in this case LPS as a pathogen-associated molecular pattern – PAMP) through activation of toll-like receptor 4 (TLR4), leading to NF-kB translocation to the nucleus and upregulation of TNFα and IL1β. While TNFα is synthesized as a precursor that is rapidly cleaved and secreted into the extracellular space, IL1β remains inside the cell in an inactive pro-form (pro-IL1β). The subsequent activation phase requires a second signal, one of which is extracellular ATP, triggering NLRP3 inflammasome multiprotein complex assembly mediated by apoptosis-associated speck-like protein (ASC). This complex activates caspase-1 which cleaves pro-IL1β into its mature, active form. Caspase-1 also cleaves the pore-forming protein gasdermin D which can form pores in the cell membrane, allowing IL1β release (*38*, *39*, *42*). Based on these described events, expected assay outcomes included high TNFα marker expression and cytokine release, as well as high pro-IL1β cell surface marker expression upon monocyte priming, and high IL1β cytokine release and inflammasome speck formation upon monocyte activation (Figure 2B).

Throughout assay duration, viability was comparable between naive monocytes and monocytes stimulated with LPS, LPS+ATP and ATP alone (Figure 2C). Monocyte purity after isolation, assessed by cell surface expression of CD14, remained high (> 80%, Supplementary Figure S1A-B) without major donor-to-donor variation. Evaluation of TNFα, IL1β, and inflammasome speck formation profiles confirmed the predicted assay results (Figure 2D-K). Specifically, the percentage of TNFα-positive cells was significantly increased in LPS-primed monocytes (Figure 2E). Furthermore, there was an average TNFα protein expression increase of 20% in primed monocytes compared to naive controls (Figure 2F). TNFα release remained high in both LPS-primed and LPS-primed and ATP-activated monocytes (Figure 2G). With regards to IL1β, LPS-priming resulted in an increase in percentage of pro-IL1β-positive monocytes (Figure 2H), and an average pro-IL1β protein expression increase of 40% was observed, compared to naive cells (Figure 2I). As expected, ATP activation led to a significant increase in IL1β cleavage and release (reaching a maximum of 2 ng/mL, Figure 2J), as well as increased inflammasome speck formation (Figure 2K).

In conclusion, transitioning from an automated, high-throughput PBMC-based to a monocyte-based assay not only more accurately recapitulated *in vivo* TLR inflammasome dynamics but also provided the resolution necessary to distinguish donor-specific phenotypes. Moreover, it enabled us to directly link T-cell activation profiles to matching-donor monocyte profiles.

### T-cell-secreted factors affect priming of surrounding monocytes and their inflammatory environment

Investigation of T-cell effects on monocyte priming and activation required a carefully designed assay timeline where T-cells were firstly isolated and activated in a 24-well format. T-cell activation was performed in a similar fashion as previously described, using anti-CD3/CD28 antibody solution. Furthermore, some wells with T-cells were treated with the JAK1/2 inhibitor Baricitinib one hour prior to anti-CD3/CD28 addition to effectively prevent activation and production of cytokines, and serve as an assay control. In this fashion, generated supernatants from multiple donors were collected after 72 hours of culture and stored for follow up stimulation of donor-matched monocytes.

The established monocyte-based priming and activation assay provided a robust platform to evaluate effects of compounds and T-cell-secreted proteins. We adapted the automated assay to treat isolated naive monocytes with compounds for one hour. Next, we incubated the cells with T-cell supernatants, cytokines, or recombinant proteins of choice for an additional four hours. We then performed monocyte priming and activation steps, as previously described. Finally, we collected monocyte supernatants for cytokine quantification and fixed the monocytes for high content imaging (**Figure 3A**).

**Fig. 3.**
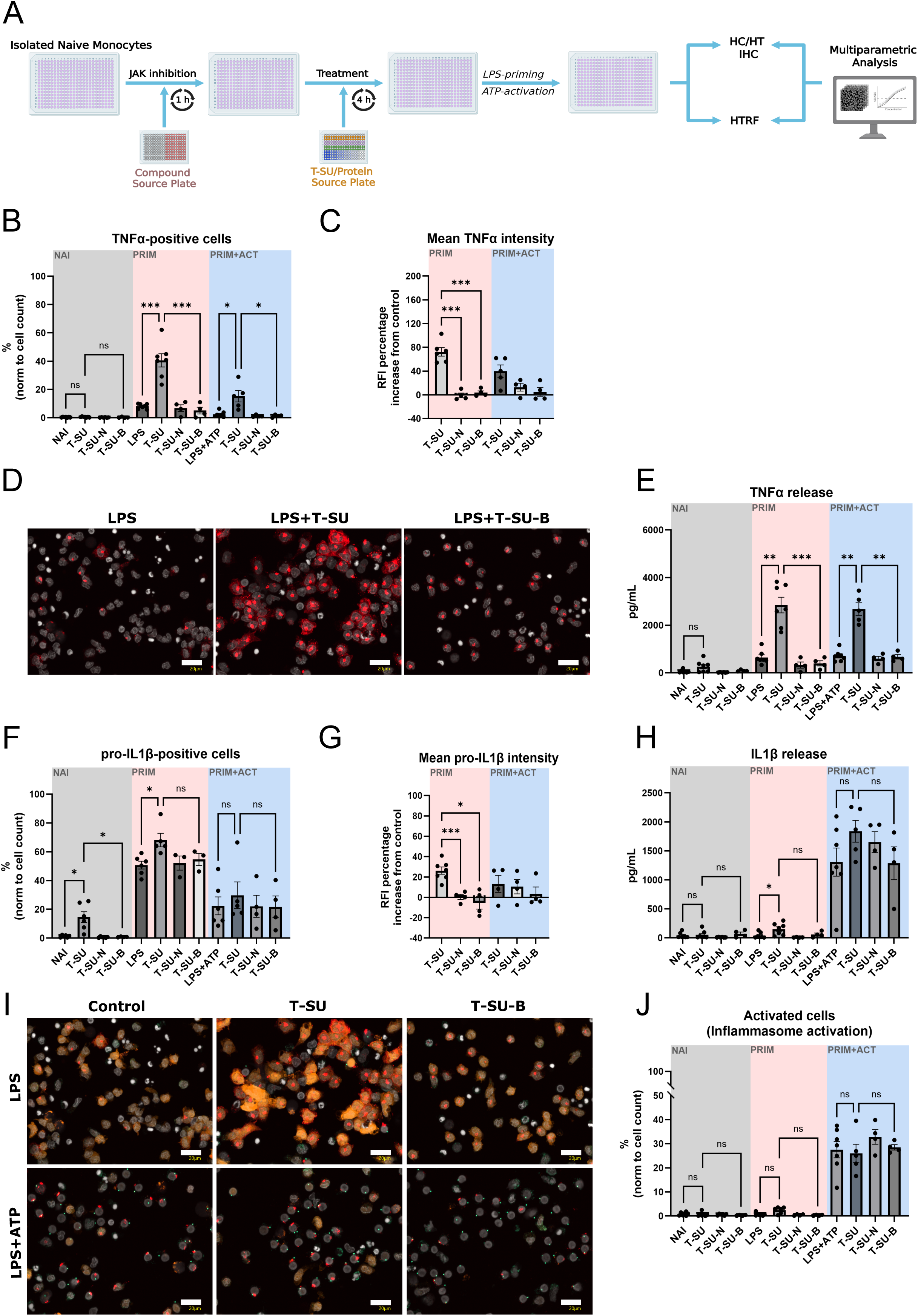
Enhanced monocyte priming *ex vivo* after stimulation with T-cell supernatant from a matched donor. **(A)** Schematic representation of HT monocyte assay, including compound treatment (1 hr) and T-cell supernatant (T-SU) or recombinant protein treatment (4 hrs), prior to usual LPS-priming (1.5 hrs) and ATP-activation (30 min) steps. Scheme created with BioRender.com. 4-hrs treatment of monocytes with matched-donor T-SU induced **(B)** higher overall percentage of TNFα-positive cells, and **(C)** a higher relative increase in mean TNFα intensity in T-SU-treated monocytes compared to controls. **(D)** Immunofluorescence images of one representative donor showing TNFα expression patterns in LPS-primed monocytes upon treatment with T-SU and T-SU-B. Scale bar = 20 µm. **(E)** Similar observations were made regarding TNFα release: Treatment of monocytes with T-SU induced a high TNFα cytokine release in both LPS-primed and LPS-primed+ATP-activated cells. Effects were reversed when stimulating monocytes with T-SU from Baricitinib-treated then activated T-cells (T-SU-B). **(F)** Treatment of monocytes with T-SU led to enhanced priming, evident by the increase in percentage of pro-IL1β-positive cells, as well as **(G)** pro-IL1β mean intensity. **(H)** Treatment of monocytes with T-SU induced a higher IL1β cytokine release in the LPS-primed state, with no effects on activation in general. **(I)** Immunofluorescence images of one representative donor showing effects of T-SU treatment on monocyte priming (top) and activation (bottom), based on pro-IL1β (orange), TNFα (red) and Pycard-ASC (green dots) expression. Scale bar = 20 µm. **(J)** No effects were observed regarding inflammasome formation/activation. Each point in the graphs represents one donor. Data show 8 independent runs. Statistical evaluation was done using Welch multiple comparisons ANOVA with Dunnett T3 correction. Significance (*p*) values are marked with * for *p* ≤ 0.05, ** for *p* ≤ 0.01, *** for *p* ≤ 0.001, **** for *p* < 0.0001, and ns for not significant. NAI=Naive monocytes; T-SU=T-cell supernatant from activated T-cells; T-SU-N=T-cell supernatant from naive T-cells; T-SU-B=T-cell supernatant from Baricitinib-treated then activated T-cells. Grey background – naive monocytes; red background – LPS-primed monocytes; blue background – LPS-primed, ATP-activated monocytes.

When looking at TNFα responses in primed monocytes, we observed a sharp increase in percentage of TNFα-positive cells, when treated with activated T-cell supernatants (T-SU) (Figure 3B, red background). Furthermore, there was a massive increase of TNFα protein expression, evaluated by mean signal intensity, and TNFα cytokine release in this treatment condition (Figure 3C-E, red background). These effects were observed only when monocytes were treated with activated T-cell supernatants, and not upon treatment with naive T-cell supernatants (T-SU-N) or Baricitinib-treated, then activated T-cell supernatants (T-SU-B). In primed-activated state (Figure 3B-E, blue background), numbers of TNFα-positive cells, as well as TNFα cytokine release, were significantly higher in T-SU-treated monocytes compared to controls. We concluded that cytokines and proteins secreted by fully activated T-cells in the inflammatory milieu have a clear impact on TNFα expression and release in both primed and primed-activated monocytes.

With respect to IL1β, interestingly we observed a significantly increased percentage of pro-IL1β-positive monocytes in naive state treated with T-SU only, compared to naive controls (Figure 3F, grey background). This confirmed that activated T-cells directly enhance monocyte priming through immunomodulatory protein secretion in their surroundings, prior to an exogenous immunogenic priming or activation stimulus. In primed state, T-SU treatment induced higher percentage of pro-IL1β-positive monocytes (Figure 3F, red background), higher pro-IL1β protein expression in general (Figure 3G, red background), and increased IL1β release (Figure 3H, red background and Figure 3I-top row images). Treatment with either T-SU-N or T-SU-B did not evoke these effects. There was no impact of T-SU on monocyte activation status, based on IL1β release and inflammasome speck formation (Figure 3H, blue background, Figure 3I-bottom row images, Figure 3J).

IFNγ is a key T-cell-secreted cytokine known to modulate monocyte function (*15*). Prior to monocyte stimulation with T-SU, we quantified the secreted IFNγ using HTRF (Supplementary Figure S2A) for each individual donor. We then diluted the supernatants in culture medium to achieve a uniform IFNγ concentration of 130 pg/mL in the assay (the least concentration quantified in a donor). To investigate whether IFNγ alone could achieve similar effects, we treated the monocytes with 500 ng/mL exogenous IFNγ, as recommended in the literature (*43*, *44*). Furthermore, we included a treatment with 100 ng/mL exogenous IL-21, as it has been shown that IL-21 enhances LPS-mediated production of inflammatory cytokines in monocyte-derived macrophages (*45*), as well as the combination of both IFNγ and IL-21. Results showed that neither of these cytokines alone, or in combination, could achieve the same enhanced priming effects on monocytes (Supplementary Figure S2B-F). Isolated IFNγ treatment only marginally increased TNFα-positive cells and release.

In summary, our results demonstrated that activated T-cells enhance monocyte priming by secretion of soluble immunomodulatory factors in their environment through a mechanism that is not solely dependent on IFNγ and IL-21.

### Soluble CD44 partially drives monocyte priming enhanced by activated T-cells

Having established that T-cell-soluble mediators influence monocyte function, we explored which specific proteins exert the greatest impact. To achieve this, we profiled the secretome of naive, 72-hours activated, and Baricitinib-treated then 72-hours activated T-cells using a proteomic screen. Detailed data processing and filtering, combined with pathway analysis tools and literature evaluation, led to the identification of nine candidate proteins with a possible impact on the monocyte environment (Supplementary Figure S3A). Out of the nine candidates, four had no significant differences in protein abundance across the different supernatant types (Inducible T-cell Costimulator Ligand – ICOSLG, Transgelin-2 – TAGLN2, Chloride Intracellular Channel 1 – CLIC1 and Attractin – ATRN). IFNγ was only detected in the supernatant of activated T-cells (ACT), as expected. YWHAE is an adaptor protein belonging to the 14-3-3 family, found primarily intracellularly. In T-cells, it is only known to be packaged into extracellular exosomes and not as a free circulating protein (*46*) and was not explored further. Peroxiredoxin-2 (PRDX2) is a key antioxidant enzyme which is released by T-cells in the extracellular space. This release is triggered by an increase of oxidative stress and reactive oxygen species, especially the production of H_2_O_2_ which is known to dramatically elevate upon T-cell activation (*47–50*). The increased abundance of PRDX2 in the activated T-cell supernatant was also reflected in our proteomic screen and served as an additional positive control. The roles of PRDX2 and other antioxidant enzymes in monocyte function have already been heavily explored in the field (*51–53*) and were not included further in our study. Matrix metalloproteinase 2 (MMP2) is another well-known activated T-cell-secreted enzyme which once released, can act as an active immunomodulator. In a mature state, however, its main role is cleavage of extracellular matrix proteins, including CD44, among others (*54*, *55*). CD44 is a critical adhesion molecule and homing receptor that binds extracellular matrix components like hyaluronan to mediate T-cell migration. Efficient T-cell motility requires a dynamic balance between attachment and detachment, a process tightly regulated by CD44 shedding into the extracellular space. MMP2 upregulation prevents T-cells from becoming permanently anchored to the matrix. Consequently, higher soluble CD44 (sCD44) amounts are produced in the surrounding environment (*55*, *56*). The increased abundance of both MMP2 and CD44 detected in our proteomic screen was thus not surprising.

The effects of sCD44 on monocyte function and differentiation are currently not well defined. Therefore, our next aim was to use the established monocyte priming and activation assay and investigate whether higher abundance of sCD44 in T-cell supernatants is responsible for the previously observed enhanced monocyte priming effect. We quantified sCD44 release in the supernatants of several donors and indeed observed higher amounts of sCD44 in the supernatants of activated T-cells (ACT), compared to naive (Supplementary Figure S3B). To determine an effective and physiological exogenous sCD44 concentration, we first performed a dose-response assay by including a concentration range from 5 to 100 ng/mL sCD44. When evaluating usual monocyte function parameters, we observed an increase in percentage of TNFα-positive monocytes, as well as higher TNFα release in primed monocytes treated with 10 ng/mL sCD44 (Supplementary Figure S3C-D, red background). Furthermore, percentage of pro-IL1β-positive cells was already increased upon treatment with 5 ng/mL sCD44 (Supplementary Figure S3E, red background). In naive and primed-activated states, sCD44 treatment did not show any effects (Supplementary Figure S3F-G).

Following these observations, we tested the impact of 10 ng/mL sCD44 on monocytes from three individual donors. The exogenous sCD44 was administered alone, in combination with 500 ng/mL IFNγ and 100 ng/mL IL-21, or directly added to T-SU to check for potential cumulative effects. With regards to impact on TNFα, we observed a small increase in percentage of primed TNFα-positive monocytes upon treatment with sCD44 alone. Remarkably, the combination of IFNγ, IL-21, and sCD44 nearly fully recapitulated the effects of T-SU alone (**Figure 4A**, red background). Addition of sCD44 to T-SU did not significantly increase the percentage of primed TNFα-positive cells compared to T-SU alone, indicating a probable saturation effect. Similar observations were made regarding TNFα cytokine release in LPS-primed monocytes and a minor but significant effect in primed-activated monocytes upon treatment with T-SU with added sCD44 (Figure 4B). sCD44 treatment, in combination with the two cytokines, enhanced monocyte priming similarly to T-SU, evident by increased percentage of pro-IL1β-positive monocytes (Figure 4C). pro-IL1β protein expression was comparably increased in T-SU-treated and IFNγ-IL-21-sCD44-treated monocytes (approximately 20% increase compared to LPS-control) (Figure 4D). No changes were observed with regards to monocyte activation (Figure 4E-F). In summary, our data demonstrated that shedding of sCD44 in the inflammatory environment by activated T-cells has an impact on monocyte function. Furthermore, combining IFNγ, IL-21 and sCD44 *ex vivo* successfully reproduces the enhanced monocyte priming by T-SU and can be used for screening applications.

**Fig. 4.**
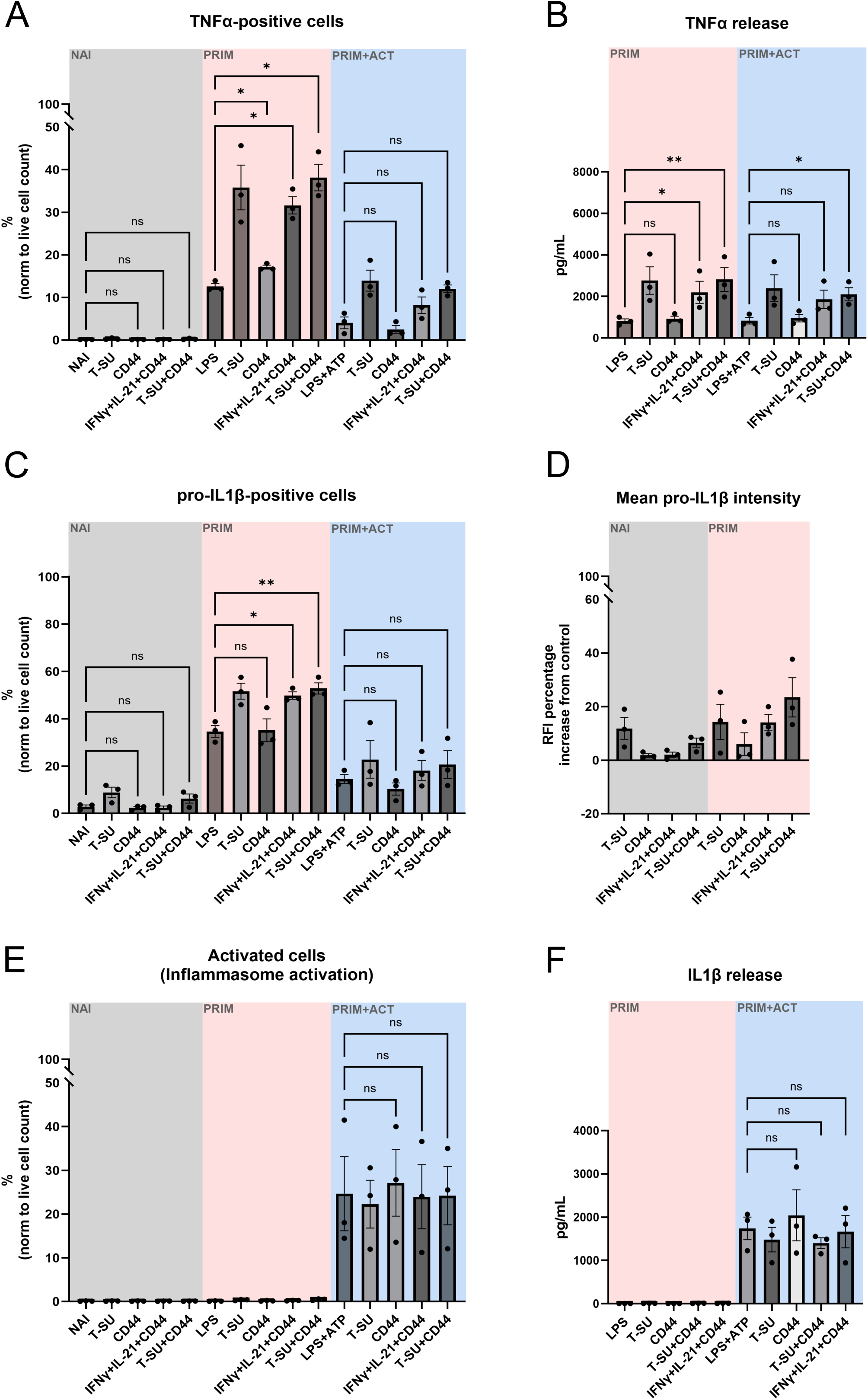
Activated T-cells release soluble CD44 which partly influences monocyte responses within the inflammatory environment. Monocyte treatment with 10 ng/mL sCD44 induced **(A)** higher percentage of TNFα-positive cells in LPS-primed state. Combined treatment with 500 ng/mL IFNγ, 100 ng/mL IL-21 and 10 ng/mL sCD44 almost fully mimicked the effects of T-SU treatment alone (red background). **(B)** Significantly increased TNFα release was observed in primed monocytes upon treatment with a combination of IFNγ, IL-21 and sCD44, as well as with T-SU and sCD44 (red background). A combined treatment had an impact on monocyte enhanced priming, evident by **(C)** percentage of pro-IL1β-positive cells (red background) and **(D)** increase of pro-IL1β protein expression based on mean intensity compared to respective controls. Addition of sCD44 did not affect monocyte activation, evident by **(E)** inflammasome speck formation and **(F)** IL1β cytokine release (blue background). Each point in the graphs represents one donor. Statistical evaluation was done using Welch multiple comparisons ANOVA. Significance (*p*) values are marked with * for *p* ≤ 0.05, ** for *p* ≤ 0.01 and ns for not significant. T-SU=T-cell supernatant from activated T-cells; Grey background – naive monocytes; red background – LPS-primed monocytes; blue background – LPS-primed, ATP-activated monocytes.

### JAK/STAT pathway is essential for T-cell-monocyte communication in an inflammatory environment

Having established that T-cell-secreted modulators significantly alter monocyte priming, we next sought to elucidate possible mechanisms driving these phenotypic shifts. Given that the JAK/STAT cascade is primarily involved in inflammation, we hypothesized that this pathway is essential for the observed functional changes in monocytes. To test this, we used the JAK inhibitors Baricitinib and Filgotinib, and initially treated PBMCs in a dose-response manner to determine an effective inhibitor concentration. Results showed that a concentration of 40 µM for both inhibitors was required to fully abolish monocyte function, reflected by reduced percentage of pro-IL1β-and TNFα-positive cells (Supplementary Figure S4A-B), as well as IL1β and TNFα cytokine release (Supplementary Figure S4C-D). As Baricitinib inhibits both JAK1 and JAK2, and has a higher and broader impact on cytokine release in contrast with the selective JAK1 inhibitor Filgotinib, we proceeded exclusively with Baricitinib for subsequent assays. Based on the dose-response metrics, we included a pre-treatment with 40 µM Baricitinib in our monocyte-based assay. JAK1/2 inhibition led to a minor but significant decrease in monocyte viability in both the naive and primed states (**Figure 5A**). Importantly, Baricitinib highly mitigated the observed T-cell enhancing effect on monocyte priming. Specifically, percentage of TNFα-positive cells (Figure 5B), TNFα protein expression (Figure 5C), and TNFα cytokine release (Figure 5D), were all significantly reduced upon T-SU treatment in the presence of Baricitinib. Although the percentage of pro-IL1β-positive monocytes was unchanged in Baricitinib-treated cells, the pro-IL1β protein expression was decreased (average decrease of 10% compared to T-SU only treated cells, Figure 5E-F). Notably, in primed state, the increased IL1β cytokine release and inflammasome activation triggered by T-SU treatment reverted to baseline (Figure 5G-H). In primed-activated state, significant effects were observed only on TNFα expression and release, also reverting to baseline in Baricitinib-treated monocytes (Supplementary Figure S5A-E). Finally, pre-treatment with Baricitinib significantly affected the previously-observed enhancing effects (Figure 4A) after addition of 10 ng/mL sCD44, along with IFNγ and IL-21 (Figure 5I).

**Fig. 5.**
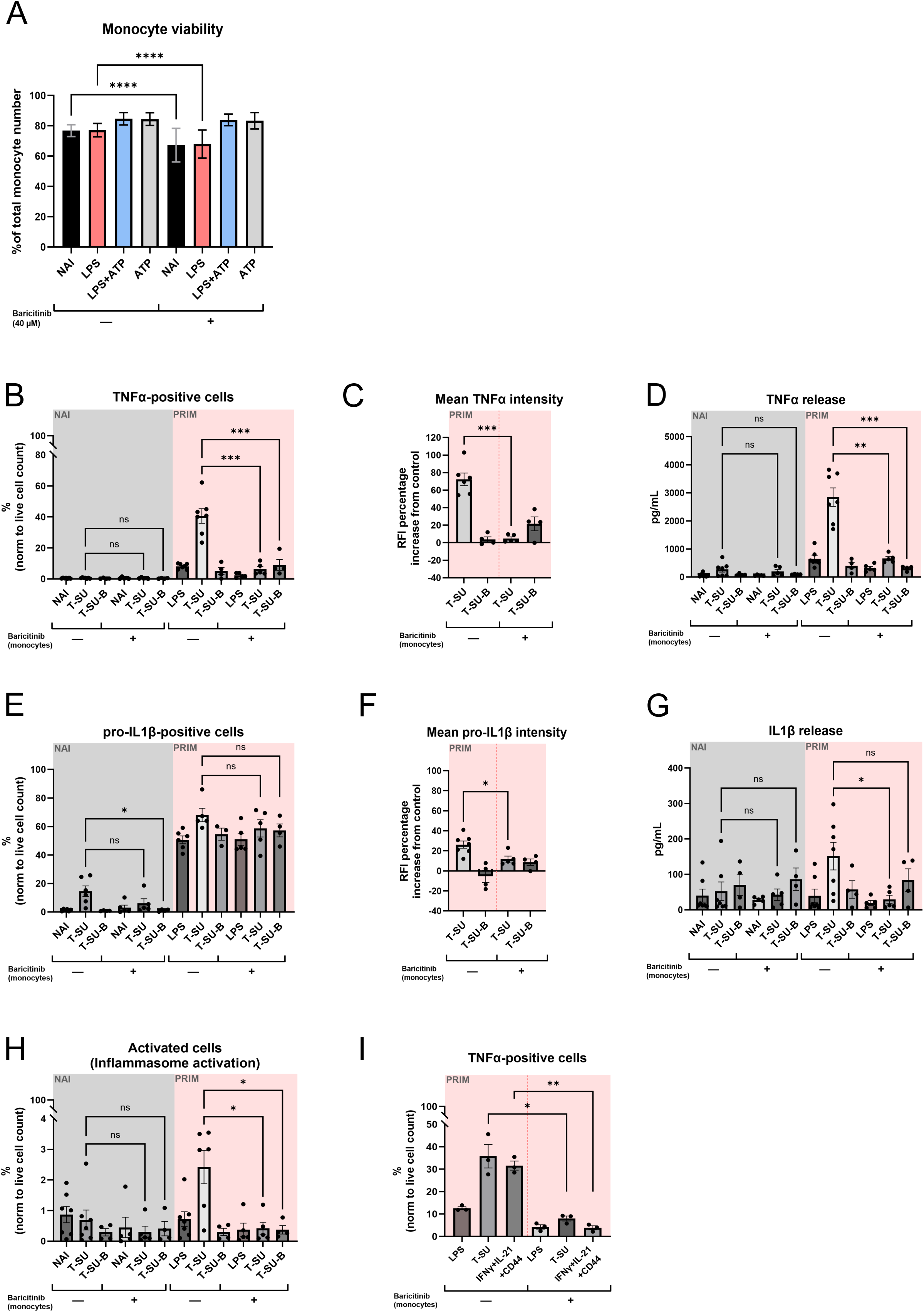
JAK/STAT pathway inhibition via Baricitinib mitigates monocyte priming and affects T-cell-monocyte communication. **(A)** Pre-treatment of monocytes with 40 µM Baricitinib slightly but significantly decreased viability by ∼10% when comparing them in naive (black bars) and LPS-primed (red bars) states. Data are given as mean ± SEM percentage of total monocyte numbers from 7 different donors quantified by single-cell high content immunofluorescence and automated image analysis based on Hoechst33342 signals. When exposing monocytes to T-SU and LPS, JAK 1/2 inhibition significantly reduced **(B)** percentage of TNFα-positive monocytes and **(C)** mean TNFα intensity compared to control. “Double inhibition” of both T-cell activation and monocyte priming via Baricitinib had more significant impacts. Similarly, **(D)** TNFα cytokine release was significantly lower after Baricitinib pre-treatment in T-SU-treated and LPS-primed monocytes. **(E)** Baricitinib “double inhibition” decreased percentage of pro-IL1β-positive monocytes (in ‘naive’ state) and **(F)** mean pro-IL1β intensity, compared to control. **(G)** IL1β cytokine release after T-SU treatment was also reduced when monocytes were pre-treated with Baricitinib. **(H)** The slight activation of monocytes and inflammasome formation upon T-SU treatment (LPS-primed state) was diminished when monocytes were pre-treated with Baricitinib. **(I)** 40 µM Baricitinib pre-treatment decreased previously observed effects of sCD44 addition on enhanced monocyte priming, with respect to percentage of TNFα-positive cells. Each point in the graphs represents one donor. Data show 4 independent runs for panels B-H and one run for panel I. Statistical evaluation was done using Welch multiple comparisons ANOVA with Dunnett T3 correction. Significance (*p*) values are marked with * for *p* ≤ 0.05, ** for *p* ≤ 0.01, *** for *p* ≤ 0.001, **** for *p* < 0.0001, and ns for not significant. NAI=Naive monocytes; T-SU=T-cell supernatant from activated T-cells; T-SU-B=T-cell supernatant from Baricitinib-treated then activated T-cells. Grey background – naive monocytes; red background – LPS-primed monocytes.

Ultimately, our findings demonstrate that the JAK/STAT cascade is a critical driver of T-cell-mediated monocyte priming, as targeted JAK 1/2 inhibition via Baricitinib successfully blocked both baseline monocyte function, as well as the enhancement and cytokine-driven synergistic effects.

## DISCUSSION

In this study, we established an automated high resolution screening platform capable of characterizing the intricate cellular cross-talk that drives inflammation by matching T-cell activation profiles with autologous donor monocytes. Our data showed that cytokines and soluble factors secreted by activated T-cells profoundly shape monocyte function by enhancing priming. Specifically, we identified sCD44 as a key modulator of monocyte priming. By combining recombinant sCD44 with IFNγ and IL-21 *ex vivo*, we recapitulated T-cell supernatant-mediated priming, providing a highly translatable system for immunomodulatory compound screening. Importantly, we identified the JAK/STAT cascade as a central driver of this immunoregulatory process.

Monocytes and monocyte-derived cells display a wide range of functional diversity. This plasticity makes them particularly responsive to their niche microenvironmental cues in health and disease (*57*). Therefore, gaining insights on the influence of other immune cells, such as T-cells, on monocyte activation, function and differentiation is of great interest, as this can improve current therapeutic strategies and reveal novel therapeutic targets. Recent studies are increasingly recognizing the T-cell-monocyte cross-talk as a dynamic spatiotemporal feedback loop where cells constantly adjust their responses based on their local environment (*23*, *58*). In cytokine signaling, the cytokine sources are often spatially inhomogeneous due to their diffusive transport as well as the surrounding tissue architecture. Locally enriched cytokine concentrations are thus crucial for proper signaling pathway induction. Moreover, strict cytokine secretion kinetics are able to dictate the immune function of responding cells (*59–61*). In a healthy state, transient and localized T-cell cytokine bursts control immune defenses typically without systemic harm. In disease however, this spatiotemporal control is dysregulated. In neuroinflammation, for instance, peripheral immune cells gain access to the central nervous system when the blood-brain-barrier becomes compromised. Both peripheral T-cells and monocytes have been shown to play a major role in modulating neuroinflammatory processes in diseases such as multiple sclerosis, Parkinson’s disease, and amyotrophic lateral sclerosis, among others (*62*). Emerging evidence has shown that bidirectional communication exists between the brain and the periphery, contributing to neurodegeneration (*63*). Therefore, dysregulation of peripheral T-cell-monocyte cross-talk may be an early indicator of neurodegenerative disease exacerbation and progression. More examples of dysregulated peripheral cell communication and migration have been seen in systemic inflammatory conditions, where T-cells and monocytes migrate towards inflamed sites only under unique cytokine gradients and can have profound effects on disease outcome. Primed monocytes circulating in such environmental niches, where T-cell-secreted pro-inflammatory cytokines and reactive oxygen species are present, are known to trigger cytokine storms that can cause severe tissue injury. Furthermore, studies have shown that monocyte populations in cancer patients are transcriptionally distinct from those of healthy individuals, suggesting that their conditioning may be due to microenvironmental inflammatory mediators, rather than tumor-specific cues (*64*, *65*).

Traditional *in vivo* animal models fail to replicate human-specific spatiotemporal mechanics of the immune system. For instance, murine monocytes do not possess identical receptor expressions or kinetics for cytokine bursts as human monocytes (*66*). Furthermore, it is very difficult to isolate, track, and model the precise cell interactions and sequential cytokine niche kinetics *in vivo*. Our human, high-throughput *ex vivo* platform eliminates these variables, offering a robust alternative that generates predictable, clinically translational data. By exposing a brief, four-hour monocyte culture to a time- and concentration-regulated, secretome-rich T-cell supernatant, we recapitulate the dynamic, localized cytokine niches and feedback loops of the human immune system. Furthermore, we demonstrate the platform’s screening capability by evaluating key T-cell secretome players and signaling pathways involved in monocyte priming.

We identified sCD44 as an active modulator of monocyte priming, further shifting the understanding of sCD44 from a passive degraded protein to an active immunomodulatory ligand. In inflammatory microenvironments, the proteolytic shedding of the CD44 extracellular domain by metalloproteinases generates a pool of sCD44 that is able to engage with surrounding immune cells (*67*, *68*). Our data indicates that sCD44 dictates monocytes’ sensitivity to secondary stimuli. This priming effect likely hinges on the ability of sCD44 to trigger low-intensity signaling cascades, preparing the monocytes for an enhanced burst and a heightened cytokine production. Mechanistically, the presence of sCD44 in the extracellular space could competitively antagonize the interactions between hyaluronan and the full-length transmembrane CD44. This may inadvertently mimic the pro-inflammatory signals typically caused by hyaluronan fragments (*56*). Furthermore, our findings suggest that sCD44 might directly interact with TLRs on the monocyte surface. In fact, other studies have shown that CD44 can regulate TLR2 (*69*) and TLR4 (*70*) signaling in monocyte-derived macrophages. The synergistic interaction between sCD44, IFNγ and IL-21 reveals that the maximum functional potency of monocytes is achieved only when these two cytokines act in combination with low dose sCD44, suggesting that monocyte priming via TLRs is not a binary switch, but rather a process of dynamic physiological tuning.

There is substantial evidence linking increased levels of sCD44 with multiple pathologies such as cancer progression and metastasis (*67*, *71*, *72*), tau aggregation (*73*) and demyelination (*74*, *75*). In context of breast cancer, cancer cell-derived sCD44 has been shown to promote IL1β secretion from macrophages, leading to a striking 40-fold higher IL1β mean serum concentration in patients compared to healthy individuals. Breast cancer cell secretome analyses and *in vitro* models in the same study pointed to similar outcomes. Furthermore, antibody neutralization of sCD44 prevented primary tumor growth and lung metastasis *in vivo* (*71*). Although breast cancer cell-derived sCD44 was the primary interest in this study, CD44-expressing effector T-cells are significantly present in the breast cancer microenvironment and likely further contribute to the related inflammasome activation. Measurement of serum sCD44 as a biomarker has a potentially high diagnostic value and future studies should focus on improving patient stratification and early cancer diagnosis based on immune cell responses to sCD44, in combination with other biomarkers (*71*, *72*). With respect to neurodegenerative diseases, a study found elevated levels of sCD44 in the CSF of patients with early multiple sclerosis (*75*). Given that CD44 is known to be particularly enriched in migrating and infiltrating T-cells (*54*), these findings support our study and suggest that presence of sCD44 in the CSF is a marker of neuroinflammation and that by using our assay, this inflammatory state could be detected in early stages in the periphery. Notably, the role of CD44 remains complex as CD44 has been shown to contribute to the resolution of inflammation as well, specifically through its expression by Treg cells (*76*), among other immune cell types. Even though these findings appear to contradict our study, especially because we cannot exclude the presence of Treg cells in our model, the role of the microenvironment comes into play regarding the localized concentration-dependent sCD44 release. In the early stages of monocyte priming and activation reflected in our assay, higher pro-inflammatory signaling cascades triggered by sCD44 could override its homeostatic functions. This microenvironmental stress can then shift the response towards an enhanced monocyte priming phenotype, validating our assay’s capability to detect early-stage peripheral inflammation. Inhibiting the JAK/STAT cascade, a highly conserved pathway involved in inflammation (*77*), reduced both the T-cell supernatant effects and the combinatorial effects of IFNγ, IL-21 and sCD44 on monocyte priming in our assay, further confirming that sCD44, along with other main T-cell-secreted cytokines, plays an active role in promoting inflammation. Together, these findings suggest that precise targeting of sCD44 can be used as a therapeutic strategy for lowering inflammation.

In conclusion, we developed a high-throughput, customizable assay platform with the ability to investigate T-cell-monocyte cross-talk *ex vivo*, as well as to investigate the role of cytokines, proteins, small molecules and drugs on T-cell activation, and monocyte priming and activation. Moving forward, this assay can be leveraged to profile patient-specific immune responses, effects of other immunomodulatory compounds, and to identify peripheral biomarkers of early-stage inflammatory disease.

## STUDY LIMITATIONS

Though the donor-matched T-cell- and monocyte-based assay offers a versatile platform for studying T-cell-monocyte interactions, it is limited in directly replicating *in vivo* systemic physiological environments. Additionally, the assay requires further validation across larger and more diverse patient samples, across ages and biological gender, to confirm its diagnostic potential and overall generalizability. Furthermore, the involvement of other activated T-cell-secreted cytokines, chemokines and proteins needs further investigation, especially anti-inflammatory cytokines such as IL-10 and IL-4, which may actively counter-regulate the observed priming effects.

## MATERIALS AND METHODS

### Study Design

The primary objective of this study is to validate automated, miniaturized *ex vivo* assay platforms for evaluating T-cell activation, and monocyte priming and activation by using isolated human naive T-cells and monocytes from anonymized peripheral blood mononuclear cell (PBMC) donors. Cells are seeded into low-volume 384-well plates (40 μL per well) and different treatment strategies are applied. To evaluate assay robustness and scalability, donor samples are processed across multiple independent experimental runs. Downstream evaluations are split into two main functional readouts. Firstly, cell supernatants are harvested to quantify cytokine release via homogeneous time-resolved fluorescence. Secondly, cells are fixed in the 384-well plates at assay end-point to perform single-cell, high content immunofluorescence imaging.

### PBMC isolation

PBMCs were isolated from buffy coats purchased from the German Red Cross (anonymized donors) by a density gradient centrifugation protocol. Briefly, the blood volume was diluted with sterile 1xDPBS and divided into 50 mL Leukosep tubes (Greiner, Cat# 227290), each filled with 17 mL of Pancoll (Pan Biotech, Cat# P04-66500). Gradient centrifugation was performed for 20 min at 700xg, RT, without centrifugation brake. The obtained leukocyte ring was transferred to a 50 mL tube and diluted up to 35 mL with sterile 1xDPBS. After a centrifugation step (10 min, 350xg, RT), erythrocyte lysis was performed using 2-3 mL of erythrocyte lysis buffer (155 mM NH4Cl, 10 mM KHCO3, 0.1 mM EDTA, diluted in ddH2O, pH 7.3). Following 3 min of lysis, the PBMC pellet was washed twice with sterile 1xDPBS (first wash – 10 min, 350xg, RT; second wash – 10 min, 120xg, RT). Cells were resuspended and counted using an automated counter (ViCell, Beckman Coulter). PBMCs were frozen at -80°C in freezing medium (RPMI medium (Thermo Fisher, Cat# 11875093) supplemented with 10% FBS, 2.5% 1M HEPES, 2% Glutamine 200 mM, 0.5% Ciprofloxacin 200 mg/mL, and 10% DMSO) at a density of 50 mio cells per mL, then transferred to liquid nitrogen for long term storage.

Frozen PBMC stocks were used for subsequent experiments or cell isolation procedures directly after thawing in culture medium (RPMI medium supplemented with 10% FBS, 2.5% 1M HEPES, 2% Glutamine 200 mM, and 0.5% Ciprofloxacin 200 mg/mL).

### T-cell isolation and culture

T-cell isolation was performed using the Human Naive Pan T-Cell Isolation Kit (Miltenyi Biotec, Cat# 130-097-095) according to manufacturer’s instructions. Briefly, PBMCs were pelleted and resuspended in MACS isolation buffer (autoMACS Rinsing Solution (Cat# 130-091-222) containing 0.5% BSA solution (Cat# 130-091-376)), and biotin antibody cocktail was added. After an incubation period of 5 min at 4°C, the cells were mixed again with isolation buffer and anti-biotin microbeads were added. The microbeads were incubated for 15 min at 4°C. Untouched naive T-cells were separated using LS columns (Cat# 130-042-401) placed on a QuadroMACS magnetic separator (Cat# 130-091-051). Cells were collected in a 15 mL tube and resuspended in RPMI-based culture medium. Purity after isolation was determined by positive immunofluorescence staining with a typical T-cell marker CD3, and negative staining with markers including CD19 and CD14.

For generation of T-cell supernatants (used for monocyte priming), naive T-cells were seeded at a density of 2 mio cells per well in a 24-well culture plate and were either kept in their naive state, or activated using 25 µL/mL anti-CD3/CD28 T-cell activation solution (Stem Cell, Cat# 10991). Full inhibition of T-cell activation was achieved by culturing the cells with 100 µM of the JAK1/2 inhibitor Baricitinib (MedChemExpress, HY-15315) for 1 hr prior to addition of the anti-CD3/CD28 activator. Following 72 hrs of culture at standard culture conditions (37°C, 5% CO2), T-cell supernatants were collected, cleared from cell debris by centrifugation, aliquoted, and stored at -80°C until further use.

Successful T-cell activation was determined by time-dependent increase in IL-2, IFNγ and TNFα release in supernatants, as well as visible morphological changes of the cells throughout culture (cell volume increase and aggregate formation after activation; (*78*)).

### High-throughput T-cell activation assay

Isolated naive T-cells from at least two donors at once were resuspended into RPMI-based culture medium and seeded into a black 384-well microplate with transparent bottom (Cell Carrier, Perkin Elmer, Cat# 6007550) using an automated multidrop dispenser (Thermo Scientific) at a density of 30,000 cells per well. Cells were left to recover for 15 min at standard culture conditions. A 384-well compound plate (PorVair low volume microplate, Cat# 221103), containing different compounds and compound serial dilutions, as well as DPBS and solvent controls, was prepared by using an automated acoustic liquid handler (Echo 525, Beckman Coulter). Compounds and solvent controls were diluted into culture medium and 10 µL of each per well were added to the T-cell assay plate using an automated i5 liquid handling station (Beckman Coulter). Cell seeding and compound pipetting schemes were pre-defined and kept consistent for each assay plate.

T-cells were cultured for 1 hr with compounds at standard culture conditions. Afterwards, culture medium with and without anti-CD3/CD28 T-cell activation solution (final concentration of 25 µL/mL) was added to the assay plate in an automated fashion using an i5 liquid handling station (Beckman Coulter). T-cells remained in culture for further 72 hrs. T-cell supernatants were collected directly from the assay plate at 24, 48 and 72 hrs of culture (15 µL per well at each timepoint) into 384-well opaque microplates (Greiner, Cat# 784075) and stored at -80°C, to be used for further cytokine quantification measurements. After the last supernatant collection at 72 hrs, T-cells were fixed with 4% paraformaldehyde (PFA, methanol-free, Thermo Fisher, Cat# 28908) for 15 min at RT, washed once and stored in 1xDPBS (50 µL per well, sealed plate) at 4°C until further immunofluorescence procedures.

### High-throughput PBMC-based inflammasome activation assay

To evaluate possible effects of JAK inhibitors on monocyte priming in a simpler manner, a high-throughput PBMC-based inflammasome activation assay was employed, as published by Blersch et al. (*41*). Briefly, PBMCs from two donors were thawed and directly seeded into a black 384-well microplate with transparent bottom (Cell Carrier, Perkin Elmer, Cat# 6007550) using a multidrop dispenser (Thermo Fisher) (density of 60,000 cells in 40 µL medium per well). The JAK inhibitors Baricitinib (MedChemExpress, HY-15315) and Filgotinib (MedChemExpress, HY-18300) were added to the cells in a dose-response manner (0.05 µM to 40 µM; 10 µL per well) and cells were incubated for 1 hr at standard culture conditions. Next, cells were primed with LPS (10 µL per well, final concentration of 20 ng/mL; InvivoGen, Cat# TLRL-PEKLPS) for 1.5 hrs, followed by activation of a subset of wells with ATP (20 µL per well, final concentration of 2 mM; Sigma, Cat# A6419) for 30 min. After the final incubation step, PBMC supernatants were collected into 384-well opaque microplates and used for cytokine quantification. PBMCs were fixed with 4% PFA for 15 min at RT, washed once and stored at 4°C until immunofluorescence procedures. All pipetting steps were conducted in an automated fashion using an i5 liquid handling station (Beckman Coulter).

### Monocyte isolation

Classical monocyte isolation (CD14+, CD16-) was performed using the Human Classical Monocyte Isolation Kit (Miltenyi Biotec, Cat# 130-117-337) according to manufacturer’s instructions. Briefly, PBMCs were pelleted and resuspended with MACS isolation buffer. Fc receptor blocking solution and biotin antibody cocktail solution were added to the cell suspension and left to incubate at RT for 5 min. After brief mixing with isolation buffer, anti-biotin microbeads were added to the mixture and incubated for 10 min at RT. Monocytes were negatively separated using LS columns placed on a QuadroMACS magnetic separator, collected in a 15 mL tube and gently resuspended in RPMI-based culture medium. Purity after isolation was determined by follow-up positive immunofluorescence staining with the classic monocyte marker CD14, and negative staining with markers including CD3 and CD19.

The isolated monocytes were used for further experiments within 9 hrs after isolation.

### High-throughput monocyte priming and activation assay

Isolated untouched naive monocytes from at least three donors at once were resuspended into RPMI-based culture medium and gently seeded into a black 384-well Cell Carrier microplate using an automated multichannel pipette at a density of 30,000 cells per well. Cells were left to recover for 15 min at standard culture conditions. The following automated and multiparametric cell screening approach was based on a previously-established monocyte priming and activation assay (*41*), with some modifications. Cell seeding and reagent pipetting schemes were pre-defined and kept consistent for each assay plate to allow for efficient metadata tracking and rapid data analysis.

Briefly, for all steps after monocyte seeding (compound, T-cell supernatant or recombinant protein addition, LPS-priming and ATP-activation), 384-deep well source plates (Matrix plates, Thermo Fisher, Cat# 4325) were prepared with medium or solved reagents according to a pre-defined layout. All pipetting steps were conducted in an automated fashion using an i5 liquid handling station (Beckman Coulter). Firstly, 10 µL per well of either the JAK 1/2 inhibitor Baricitinib (final concentration of 40 µM) or 1xDPBS control were added onto the monocytes and incubated for 1 hr at standard culture conditions. Next, 20 µL per well of matched donor T-cell supernatant (from naive (*T-SU-N*), activated (*T-SU*), or Baricitinib-treated then activated T-cells (*T-SU-B*); final IFNγ concentration in supernatants from activated T-cells quantified at 130 pg/mL), recombinant IFNγ (500 ng/mL; Cell Signaling, Cat# 80385), recombinant IL-21 (100 ng/mL; Miltenyi Biotec, Cat# 130-095-768), or recombinant soluble CD44 (sCD44; 10 ng/mL; Ray Biotech Cat# 230-30228) were dispensed onto the monocytes and incubated for 4 hrs at standard culture conditions. Afterwards, selected wells were primed with LPS (10 µL per well, final concentration of 20 ng/mL; InvivoGen, Cat# TLRL-PEKLPS) for 1.5 hrs, followed by activation of another subset of wells with ATP (10 µL per well, final concentration of 2 mM; Sigma, Sigma, Cat# A6419) for 30 min at standard culture conditions. Due to the high-throughput format, all tested conditions could be carried out in one assay plate with multiple replicates per condition and per donor.

After the final incubation step, monocyte supernatants were collected into 384-well opaque microplates and either stored at -80°C or used directly for further cytokine quantification measurements. Monocytes were fixed with 4% PFA for 15 min at RT, washed once and stored with 1xDPBS (50 µL per well, sealed plate) at 4°C until further immunofluorescence procedures.

### sCD44 dose-response assay

Dose-dependent effects of sCD44 on monocyte priming and activation were investigated in a similar, high-throughput fashion as previously explained. Isolated naive monocytes from one donor were resuspended into RPMI-based culture medium and gently seeded into a black 384-well assay microplate. Different concentrations of sCD44 (range from 2 ng/mL to 100 ng/mL) were prepared into a 384-deep well source plate, pipetted directly onto the monocytes and incubated for 4 hrs at standard culture conditions. A subset of wells was further LPS-primed and ATP-activated, as previously mentioned. The effects of sCD44 on monocytes were evaluated in a similar multiparametric analysis, particularly focusing on changes in pro-IL1β-positive cell numbers, TNFα-positive cell numbers and TNFα release in LPS-primed cells. An effective sCD44 final concentration of 10 ng/mL was determined to have a significant effect on monocyte priming. Recombinant sCD44 protein was tested for presence of endotoxins using the Pierce LAL Chromogenic Endotoxin Quantitation Kit (Thermo Scientific, Cat# 88282). At a concentration of 5 µg/mL, the endotoxin level was determined to be lower than 0.1 EU per µg, in alignment with the commercial datasheet.

### Quantification of cytokine release

To quantify release of IL1β, TNFα, IL-2, and IFNγ in immune cell supernatants, homogeneous time-resolved fluorescence (HTRF) technology (Revvity) was utilized. This technology combines proximity-based fluorescence resonance energy transfer (FRET) with time-resolved detection to eliminate background autofluorescence.

HTRF protocols were followed according to manufacturer’s instructions (Revvity, Cat# 62HIL1BPEH, 62HTNFAPEH, 62HIL02PEG, and 62HIFNGPEH). Signal evaluation was performed using a dual-wavelength ratiometric measurement (665/620 nm) on a microplate reader (SpectraMax Paradigm multi-mode microplate reader, Molecular Devices) to automatically normalize for well-to-well variations. Sample concentrations were quantified using a 4-parameter logistic (4PL) curve fit.

### Quantification of sCD44 release

Release of sCD44 in T-cell supernatants was quantified using the Human sCD44std ELISA Kit (Invitrogen, Cat# BMS209-2) according to manufacturer’s instructions. Briefly, T-cell supernatants were diluted 1:100 using sample diluent and pipetted in duplicate into washed, pre-coated microwell strips (100 µL per well). A 1:2 serial dilution from the provided sCD44 standard was prepared and added to the microwell strips (100 µL per well). Sample diluent was used as a negative control. Next, HRP-conjugate was added (50 µL per well) and the samples were left to incubate for 3 hrs at RT on a microplate shaker, covered with an adhesive film. Next, wells were emptied, washed 3 times with 1x wash buffer using an automated pipette, and 100 µL of TMB substrate solution were added per well. The stripes were incubated at RT on a microplate shaker, covered from light, until visible color development was observed (approximately 8-10 min after substrate addition). The enzymatic reaction was stopped by addition of 100 µL Stop solution per well. Absorbance at 450 nm was read on a microplate reader (SpectraMax Paradigm, Molecular Devices). Sample concentrations were quantified based on the generated standard curve using a 5-parameter logistic (5PL) curve fit.

### Immunofluorescence and high content single-cell imaging

To assess immune cell marker expression, immunofluorescence was performed on PFA-fixed cells. Initially, blocking and permeabilization were done for 20 min using sterile 1xDPBS containing 1% Bovine Serum Albumin (Sigma) and 0.5% Triton-X-100 (Sigma), by dispensing 20 µL per well (384-well format, automated i5 pipettor-Beckman Coulter). Next, the antibody staining solution was prepared into blocking/permeabilization buffer containing 1 µg/mL Hoechst33342 (Sigma). The following conjugated antibodies were used: Pycard-ASC-AF488 (BioSS Antibodies, Cat# bs-6741R-BF488, 1:500 dilution), TNFα-AF647 (Cell Signaling, Cat# 60959BC, 1:100 dilution), IL1β-AF594 (R&D Systems, Cat# IC201T, 1:50 dilution), CD3-AF488 (BioLegend, Cat# 344810, 1:500), CD14-PE (BD Pharmingen, Cat# 562691, 1:50), and CD19-APC (BioLegend, Cat# 302220, 1:50). The antibody staining solution was pipetted into a 384-deep well source plate (30 µL per source well) (Matrix plates, Thermo Fisher, Cat# 4325). Following blocking, 20 µL of antibody solution per well were dispensed onto the cells in an automated fashion. The staining solution was incubated for 1 hr at RT in low-light conditions. Cells were then washed once with 1xDPBS, and the plate was sealed and stored at 4°C until image acquisition.

Cells were imaged on an automated confocal spinning-disk fluorescence microscope CV8000 (Yokogawa) using a 40x water objective. 16 image fields per well were taken as maximum intensity projections of a z-stack (3 µm interval). Image acquisition for inflammasome activation markers included the following settings: Hoechst images at 405 nm wavelength taken using 150 ms exposure time, Pycard-Asc and TNFα images at 488 nm and 640 nm, respectively, taken simultaneously using 100 ms and 400 ms exposure time, and pro-IL1β images at 561 nm taken using 400 ms exposure time. Image acquisition for surface markers included the following settings: Hoechst images at 405 nm wavelength taken using 150 ms exposure time, CD3 images at 488 nm taken using 200 ms exposure time, CD14 images at 561 nm taken using 400 ms exposure time, and CD19 images at 640 nm taken using 200 ms exposure time.

Automated single-cell image analysis was performed using the Cell Pathfinder software (Yokogawa, R3.05). Briefly, a cell segmentation algorithm was applied based on nuclear Hoechst signals. Total and live cell counts were quantified according to nuclear diameter and mean Hoechst signal intensities. Cell boundaries were artificially determined by dilating the region of the cells around their nuclei. Cells were considered positive for other expression markers only if the certain marker of interest was localized within the artificially-determined cell boundary. Spot/granule detection algorithms were applied to evaluate presence of inflammasome ASC-specks. Single cell features were obtained and data were analyzed using JMP® (19.0.0) and GraphPad Prism® (11.0.1).

### Proteomics

Collected T-cell supernatants from a single donor (activated T-cells, naive T-cells, and Baricitinib-treated then activated T-cells), as well as a medium control sample, were used for a proteomics analysis to detect secreted T-cell proteins in supernatants.

### Peptide preparation

Protein samples were processed with the SP3-approach (*79*). Briefly, protein solutions with 20 µg protein were subjected to cysteine reduction and alkylation with 20 mM DTT and 40 mM iodoacetamide in 50 mM triethylammonium bicarbonate (TEAB). Then, a mixture of hydrophilic carboxylate-coated magnetic beads (equal amounts of Sera-Mag SpeedBeads, GE Healthcare, Cat# 45152105050250 and Cat# 65152105050250) were added at a bead:protein ratio of 10:1 (w/w). Protein binding was induced by adding 3 volumes of ethanol and mixing for 5 min. Beads with bound protein were washed three times with 80% ethanol and finally subjected to overnight tryptic digestion in 50 mM TEAB at 37 °C using a trypsin:protein ratio of 1:25. Peptide solutions were separated from the magnetic beads, dried in a vacuum concentrator, and stored at -20°C. Before measurements, 10 µg of peptides were further desalted with C18 ZipTips (Merck Millipore, Darmstadt, Germany) to ensure complete removal of beads.

### LC-MS analysis

Peptides were separated with a Dionex Ultimate 3000 RSLC nano HPLC system (Dionex GmbH, Idstein, Germany). 10 μg of peptides were dissolved in 10 μL 0.1% formic acid (FA, solvent A) and 1 µL was injected onto an analytical column (400 mm length, 75 µm inner diameter, ReproSil-Pur 120 C18-AQ, 3 µm). Peptides were separated during a linear gradient from 5% to 35% solvent B (90% acetonitrile, 0.1% FA) at 300 nL/min within 150 min. The LC was coupled to an Orbitrap Fusion Lumos mass spectrometer (Thermo Fisher Scientific, Bremen, Germany). Data-independent acquisition was performed with the following scan parameters: 47 windows of variable width plus 1 Da overlap covering m/z 350 to 1155. Isolated ions were fragmented with higher energy collision induced dissociation (HCD) with 23%, 28%, and 33% stepped collision energy. Fragments were detected in the Orbitrap detector (profile mode) with a resolution of 30,000 in the range of 200-1800 m/z. AGC target was 500,000, maximum injection time 54 ms. Every 3 s, an MS1 scan was recorded in the range of 330-1400 m/z, resolution = 60,000.

Raw data processing and database search were performed with Proteome Discoverer software 3.2.0.450 (Thermo Fisher Scientific). The Chimerys search node was used (v4.0.21, Inferys 4.7.0 model) with the Uniprot SwissProt reference proteomes including isoforms (human as of 10/2024, 42,423 sequences; bovine as of 01/2026, 51,886 sequences) and a contaminants database (*80*). Oxidation on methionine was set as dynamic modification, carbamidomethyl on cysteine as fixed modification. FDR was set to 1% and abundances were calculated from MS2 apices.

After initial processing, a total of 1054 proteins (1% FDR) were identified among the different samples. Based on protein database accession numbers and after using the published contaminants database SPROUTS_DB (*81*) to filter out culture supernatant contaminants and nuclear proteins, 508 proteins remained, out of which 191 had a detection coverage above 1%. Proteins showing higher abundance in the medium control compared to all other samples were also filtered out, resulting in 40 differentially-expressed proteins. Next, the PANTHER pathway analysis tool (*82*) and data from the Human Secretome (*83*) were used to identify strong candidate proteins which are T-cell-related and soluble. Combined with a thorough literature search, 9 candidate proteins with a possible impact on the monocyte environment were identified. Normalized protein abundances were plotted on a heatmap, comparing supernatant from activated T-cells to supernatants from naive and Baricitinib-treated then activated T-cells, and used as a guiding point for further experiments.

### Statistical analysis

Data preprocessing was done using JMP® (19.0.0) and Microsoft Excel (Microsoft 365). Data were plotted and analyzed using GraphPad Prism® (11.0.1) and are given as mean ± SD/SEM (unless otherwise specified in the figure legends). Statistical significance was primarily determined by multiple comparisons ANOVA (Welch ANOVA) with Dunnett T3 correction. Other tests performed are specifically indicated in the figure legends. Significance (*p*) values are marked with * for *p* ≤ 0.05, ** for *p* ≤ 0.01, *** for *p* ≤ 0.001, **** for *p* < 0.0001, and ns for not significant.

## SUPPLEMENTARY MATERIALS

Supplementary figures (Figs S1 to S5) and tables (Table S1 and S2) are available under Supplementary Materials.

## ACKNOWLEDGEMENTS

The authors acknowledge Ayse Ulusoy for critical reading of the manuscript.

## Author Contributions

Conceptualization: MSh, PD

Methodology: MSh, JB, MSy, DS, PD

Investigation: MSh, JB, BF

Validation: MSh, JB, BF, MSy

Data Curation: MSh, JB

Formal analysis: MSh; JB

Writing – Original Draft: MSh

Writing – Review & Editing: All authors Funding Acquisition: PD, MSy.

## Data and Materials Availability

All data are available in the main text or the supplementary materials.

