## Supplementary Figures 1-5 for "High-Throughput Profiling Approach of Adaptive and Innate Immunity Cross-Talk Reveals Enhancers of Monocyte Priming"

A

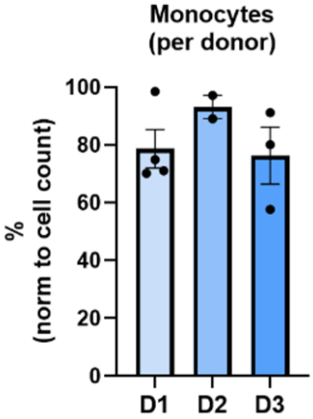

Monocytes
(per donor)
%
(norm to cell count)
100
80
60
40
20
0
D1
D2
D3


B

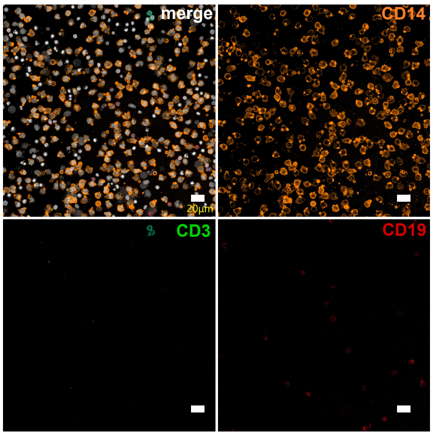

merge
20µm
CD14
CD3
CD19

**Fig. S1. Quantification of primary human monocytes after negative isolation. (A)** Negative isolation of primary human monocytes yielded 80% of pure monocytes, quantified by immunofluorescence – cells positive for the classical monocyte marker CD14. Quantification was done based on 3 different donors (D1-D3). **(B)** Immunofluorescence images of one representative monocyte donor/sample. Scale bar = 20 µm.

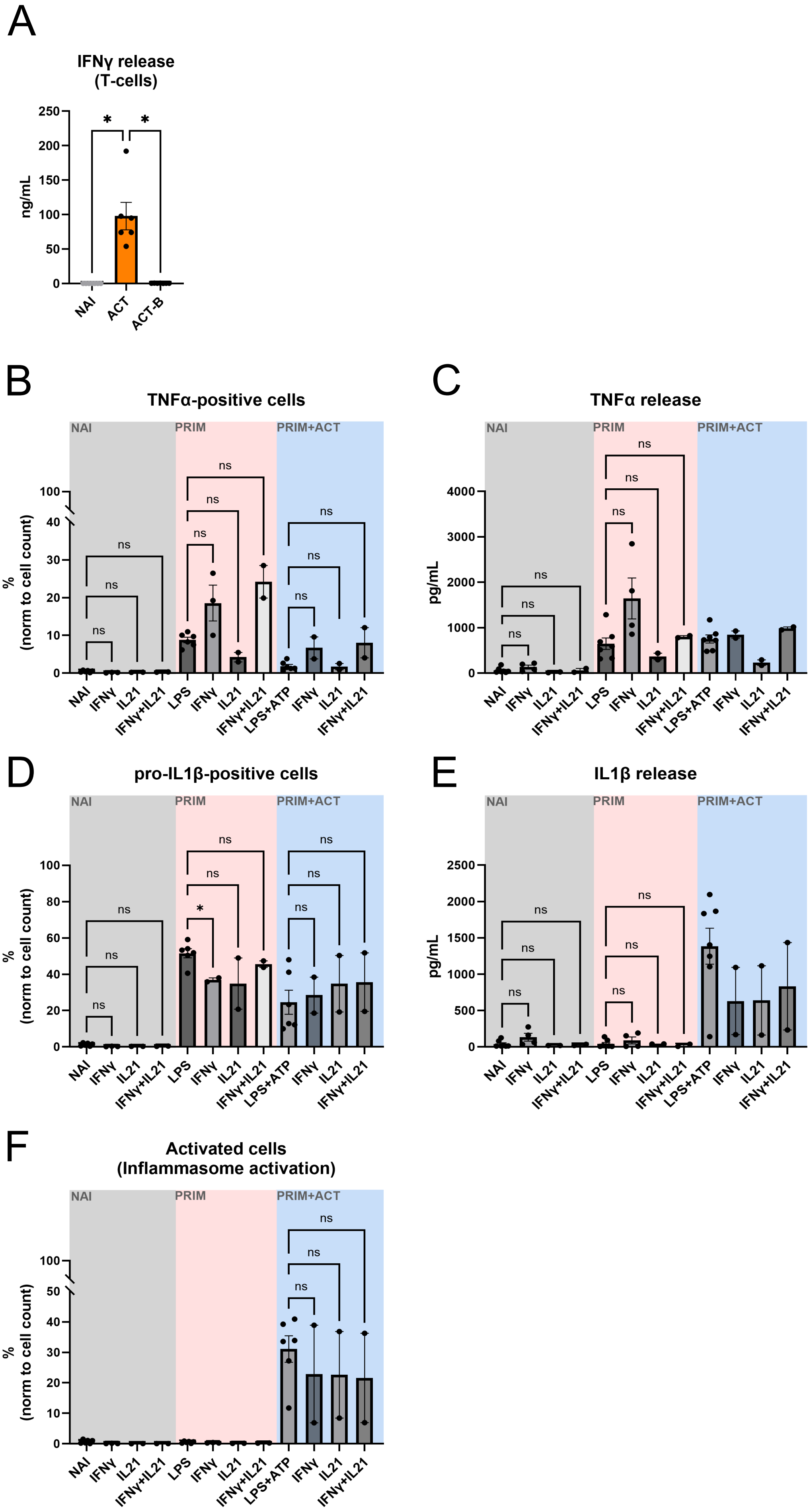

A
IFNγ release
(T-cells)
ng/mL
250
200
150
100
50
0
*
*
NAI
ACT
ACT-B

B
TNFα-positive cells
NAI
PRIM
PRIM+ACT
%
(norm to cell count)
100
40
30
20
10
0
ns
ns
ns
ns
ns
ns
ns
ns
ns
NAI
IFNγ
IL21
IFNγ+IL21
LPS
IFNγ
IL21
IFNγ+IL21
LPS+ATP
IFNγ
IL21
IFNγ+IL21

C
TNFα release
NAI
PRIM
PRIM+ACT
pg/mL
4000
3000
2000
1000
0
ns
ns
ns
ns
ns
ns
NAI
IFNγ
IL21
IFNγ+IL21
LPS
IFNγ
IL21
IFNγ+IL21
LPS+ATP
IFNγ
IL21
IFNγ+IL21

D
pro-IL1β-positive cells
NAI
PRIM
PRIM+ACT
%
(norm to cell count)
100
80
60
40
20
0
ns
ns
ns
ns
ns
*
ns
ns
ns
NAI
IFNγ
IL21
IFNγ+IL21
LPS
IFNγ
IL21
IFNγ+IL21
LPS+ATP
IFNγ
IL21
IFNγ+IL21

E
IL1β release
NAI
PRIM
PRIM+ACT
pg/mL
2500
2000
1500
1000
500
0
ns
ns
ns
ns
ns
ns
NAI
IFNγ
IL21
IFNγ+IL21
LPS
IFNγ
IL21
IFNγ+IL21
LPS+ATP
IFNγ
IL21
IFNγ+IL21

F
Activated cells
(Inflammasome activation)
NAI
PRIM
PRIM+ACT
%
(norm to cell count)
100
50
40
30
20
10
0
ns
ns
ns
NAI
IFNγ
IL21
IFNγ+IL21
LPS
IFNγ
IL21
IFNγ+IL21
LPS+ATP
IFNγ
IL21
IFNγ+IL21

**Fig. S2. Addition of exogenous IFNγ and IL-21 does not mimic effects of T-cell supernatants.** **(A)** Treatment of T-cells with 100 µM Baricitinib effectively prevented activation, indicated by decreased release of IFNγ in the supernatants after 72 hrs of culture. Each point represents one donor. Statistical evaluation was done with Kruskal-Wallis nonparametric ANOVA with Dunn’s multiple comparisons test. No boosting of monocyte priming after exogenous IFNγ (500 ng/mL) and/or IL-21 (100 ng/mL) addition, with respect to **(B)** percentage of TNFα-positive cells, **(C)** TNFα cytokine release, **(D)** percentage of pro-IL1β-positive cells, **(E)** IL1β cytokine release, and **(F)** percentage of activated monocytes. Each point in the graphs represents one donor. Data show 2 independent runs. Statistical evaluation was done using Welch multiple comparisons ANOVA. Significance ($p$) values are marked with * for $p \leq 0.05$ and ns for not significant. NAI=Naive monocytes; T-SU=T-cell supernatant from activated T-cells; T-SU-N=T-cell supernatant from naive T-cells; T-SU-B= T-cell supernatant from Baricitinib-treated then activated T-cells. Grey background – naive monocytes; red background – LPS-primed monocytes; blue background – LPS-primed, ATP-activated monocytes.

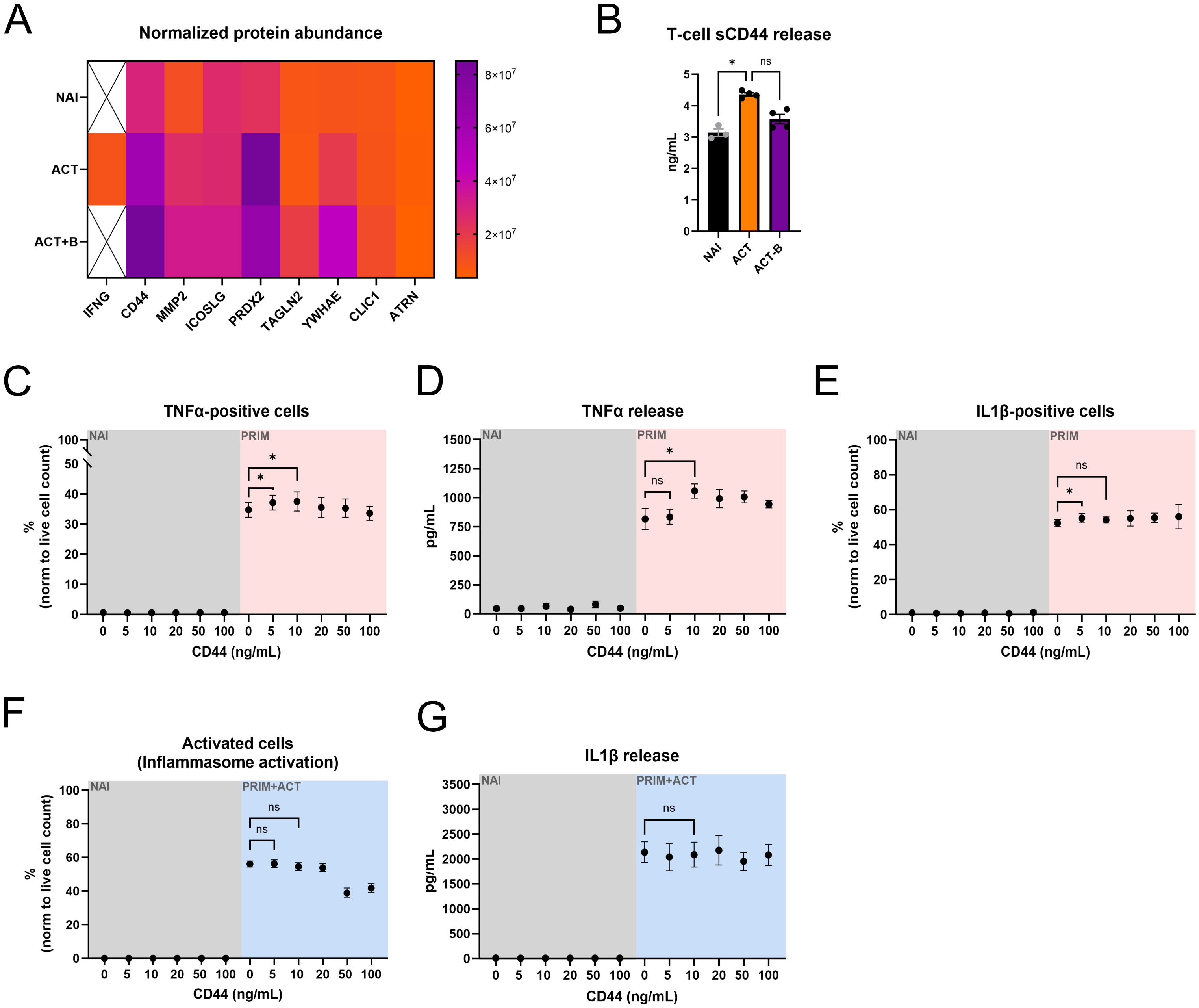


A
Normalized protein abundance
NAI
ACT
ACT+B
IFNG
CD44
MMP2
ICOSLG
PRDX2
TAGLN2
YWHAE
CLIC1
ATRN
$8×10^7$
$6×10^7$
$4×10^7$
$2×10^7$

B
T-cell sCD44 release
ng/mL
5
4
3
2
1
0
* 
ns
NAI
ACT
ACT-B

C
TNFα-positive cells
% (norm to live cell count)
100
50
40
30
20
10
0
NAI
PRIM
*
*
0 5 10 20 50 100 0 5 10 20 50 100
CD44 (ng/mL)

D
TNFα release
pg/mL
1500
1250
1000
750
500
250
0
NAI
PRIM
ns
*
0 5 10 20 50 100 0 5 10 20 50 100
CD44 (ng/mL)

E
IL1β-positive cells
% (norm to live cell count)
100
80
60
40
20
0
NAI
PRIM
*
ns
0 5 10 20 50 100 0 5 10 20 50 100
CD44 (ng/mL)

F
Activated cells
(Inflammasome activation)
% (norm to live cell count)
100
80
60
40
20
0
NAI
PRIM+ACT
ns
ns
0 5 10 20 50 100 0 5 10 20 50 100
CD44 (ng/mL)

G
IL1β release
pg/mL
3500
3000
2500
2000
1500
1000
500
0
NAI
PRIM+ACT
ns
0 5 10 20 50 100 0 5 10 20 50 100
CD44 (ng/mL)

**Fig. S3. Evaluation of T-cell-secreted proteins and effects of soluble CD44. (A)** Normalized protein abundances of T-cell-related soluble proteins detected in T-cell supernatants from one donor (post-data-cleanup). NAI=Naive T-cells, ACT=72 hrs-activated T-cells, ACT+B=Baricitinib-treated, 72 hrs-activated T-cells. **(B)** Quantified release (ELISA) of soluble CD44 (sCD44) protein by T-cells. 72 hrs-activated T-cells (orange bar) released higher amounts of sCD44 compared to naive T-cells (black bar). This release was not significantly affected by JAK 1/2 inhibition (purple bar). Each point represents one donor. Statistical evaluation was done with Kruskal-Wallis nonparametric ANOVA with Dunn’s multiple comparisons test. **(C)** Increase in percentage of TNFα-positive monocytes at 5 and 10 ng/mL treatment (LPS-primed monocytes). **(D)** Increased TNFα secretion was observed in LPS-primed monocytes treated with 10 ng/mL sCD44. **(E)** Increase in percentage of pro-IL1β-positive monocytes at 5 ng/mL treatment (LPS-primed). No effects of sCD44 were observed on monocyte activation based on **(F)** percentage of monocytes with activated inflammasomes and **(G)** IL1β cytokine release. Data in the dose-response graphs are given as mean ± SD of one representative donor. Statistical evaluation was done using Welch multiple comparisons ANOVA. Significance ($p$) values are marked with * for $p \leq 0.05$ and ns for not significant. Grey background – naive monocytes; red background – LPS-primed monocytes; blue background – LPS-primed, ATP-activated monocytes.

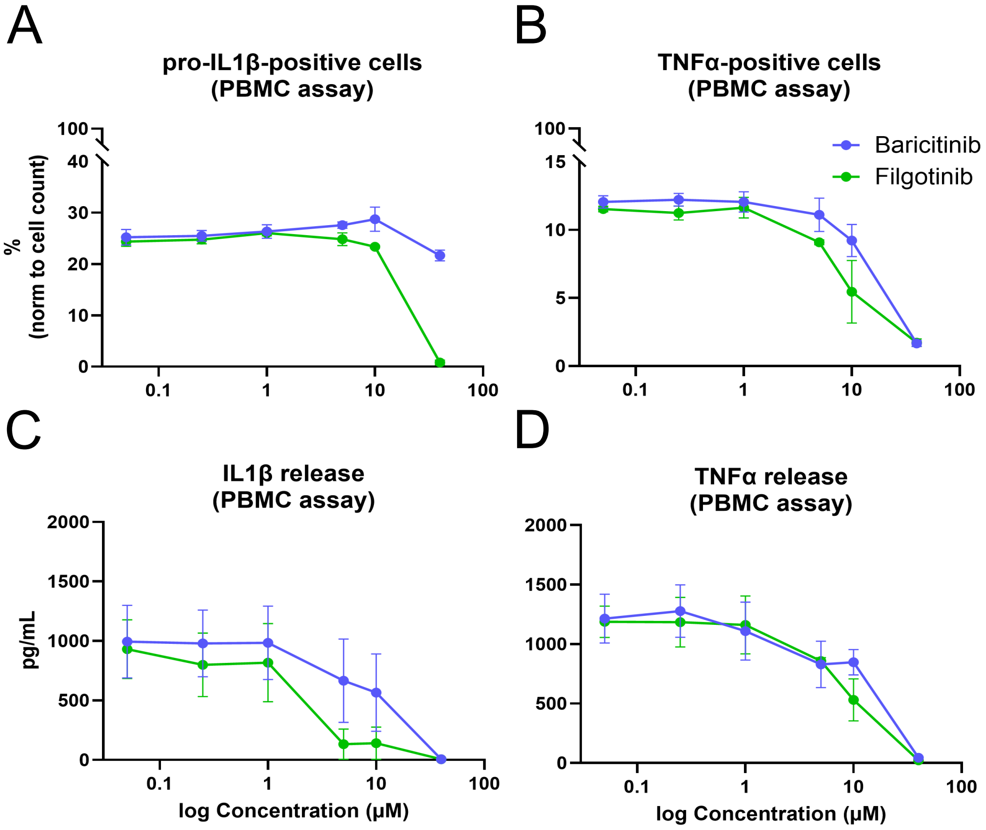


A
pro-IL1β-positive cells
(PBMC assay)
%
(norm to cell count)
100
40
30
20
10
0
0.1
1
10
100
B
TNFα-positive cells
(PBMC assay)
Baricitinib
Filgotinib
100
15
10
5
0
0.1
1
10
100
C
IL1β release
(PBMC assay)
pg/mL
2000
1500
1000
500
0
0.1
1
10
100
log Concentration (µM)
D
TNFα release
(PBMC assay)
2000
1500
1000
500
0
0.1
1
10
100
log Concentration (µM)

**Fig. S4. Baricitinib and Filgotinib dose-response treatment effects on PBMCs.** Complete inhibition of priming effects observed when treating PBMCs with 40 µM of JAK inhibitors based on: **(A)** percentage of pro-IL1β-positive monocytes, **(B)** percentage of TNFα-positive monocytes, **(C)** IL1β release and **(D)** TNFα release. Data are given as mean ± SEM from 2 individual PBMC donors. Data show 3 independent assay runs.

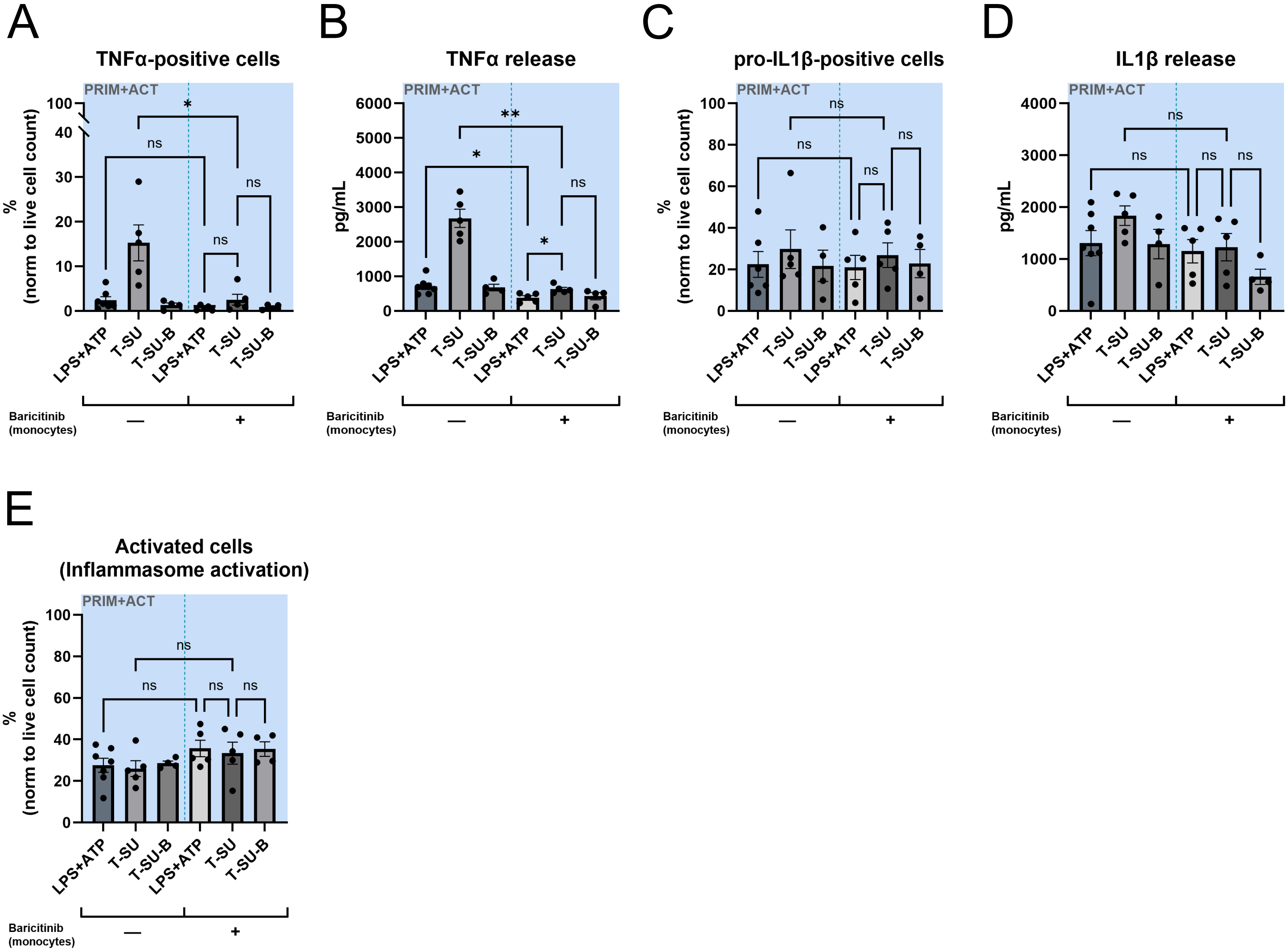


A
TNFα-positive cells
PRIM+ACT
% (norm to live cell count)
100
40
30
20
10
0
*
ns
ns
ns
LPS+ATP
T-SU
T-SU-B
LPS+ATP
T-SU
T-SU-B
Baricitinib (monocytes)
—
+
B
TNFα release
PRIM+ACT
pg/mL
6000
5000
4000
3000
2000
1000
0
**
*
ns
*
LPS+ATP
T-SU
T-SU-B
LPS+ATP
T-SU
T-SU-B
Baricitinib (monocytes)
—
+
C
pro-IL1β-positive cells
PRIM+ACT
% (norm to live cell count)
100
80
60
40
20
0
ns
ns
ns
ns
LPS+ATP
T-SU
T-SU-B
LPS+ATP
T-SU
T-SU-B
Baricitinib (monocytes)
—
+
D
IL1β release
PRIM+ACT
pg/mL
4000
3000
2000
1000
0
ns
ns
ns
ns
LPS+ATP
T-SU
T-SU-B
LPS+ATP
T-SU
T-SU-B
Baricitinib (monocytes)
—
+
E
Activated cells (Inflammasome activation)
PRIM+ACT
% (norm to live cell count)
100
80
60
40
20
0
ns
ns
ns
ns
LPS+ATP
T-SU
T-SU-B
LPS+ATP
T-SU
T-SU-B
Baricitinib (monocytes)
—
+

**Fig. S5. Impact of JAK/STAT pathway inhibition on monocyte and T-cell activation.** Pre-treatment of monocytes with 40 µM Baricitinib decreased **(A)** percentage of TNFα-positive monocytes and **(B)** TNFα release in T-SU-treated, LPS-primed and ATP-activated condition. No significant effects were observed for number of pro-IL1β-positive cells **(C)**, IL1β release **(D)**, and inflammasome formation **(E)**. Each point in the graphs represents one donor. Data show 4 independent runs. Statistical evaluation was done using Welch multiple comparisons ANOVA. Significance ($p$) values are marked with * for $p \leq 0.05$, ** for $p \leq 0.01$, and ns for not significant. NAI=Naive monocytes; T-SU=T-cell supernatant from activated T-cells; T-SU-B=T-cell supernatant from Baricitinib-treated then activated T-cells. Grey background – naive monocytes; red background – LPS-primed monocytes.
